# Secreted tryptophan metabolites mediate reductive iron acquisition by *Rhodanobacter* in a heavy metal contaminated aquifer

**DOI:** 10.64898/2026.12.15.774361

**Authors:** Allison Hung, Alexey Kazakov, Suzanne M. Kosina, Chelsea M. Hernandez, Trent R. Northen, Adam P. Arkin

## Abstract

Uranium processing at the Oak Ridge Reservation (ORR) has created steep well-to-well gradients in pH, nitrate, and heavy metals, where 16S metagenomic surveys at this site place the *Rhodanobacter* genus at up to 82% of the microbial community in the most contaminated wells. Here, we investigated iron bioavailability and iron acquisition strategies as key selective pressures at the ORR. Sequential extraction data from sediment cores confirm that the fraction of bioavailable iron is severely depleted, with the vast majority sequestered in reducible iron oxides and crystalline lattices. Comparative genomics across 37 publicly available *Rhodanobacter* genomes (36 from the ORR) revealed a lack of canonical high-affinity ferric iron acquisition, and an abundance of Fur-regulated siderophore receptors, yet no siderophore biosynthetic clusters or canonical high-affinity ferric iron transporters. While this points to xenosiderophore piracy, it leaves open how *Rhodanobacter* acquires iron in heavily contaminated wells where heterospecific siderophore donors are scarce. This question motivated our functional screens. Pooled transposon fitness profiling (RB-TnSeq) uncovered a graded response: moderate iron depletion selected for vitamin B12-dependent ribonucleotide synthesis and mild reliance on a Fur-regulated TonB-dependent receptor (TBDR), whereas severe starvation intensified dependence on exogenous scavenging while simultaneously requiring the export and re-import machinery of a self-supplied route: a MarR-regulated tripartite efflux pump and Fur-regulated Ftr1-family transporter. Correspondingly, severely iron-starved *Rhodanobacter* isolates secrete a suite of redox-active tryptophan catabolites, including 3-hydroxyanthranilic acid (3-HAA) alongside its oxidative dimer cinnabarinic acid, xanthurenic acid, and kynurenic acid, which were all identified by LC-MS/MS and UV-visible spectroscopy against authentic standards. Low-iron supernatants reduced insoluble Fe^3+^ to bioavailable Fe^2+^ and mobilized iron from both soluble complexes and amorphous ferric oxyhydroxide (ferrihydrite)-coated particles, though not from crystalline hematite, representing an operational lower bound of 101-207 μM 3-HAA-equivalent reductant based on 3-HAA’s 3:1 molar stoichiometry. Targeted transposon mutants for 3-hydroxyanthranilate 3,4-dioxygenase (HAO) and tryptophan 2,3-dioxygenase (TDO) displayed increased and decreased fitness under low iron, respectively, directly linking kynurenine-pathway flux to survival. Because 3-HAA undergoes irreversible oxidative dimerization into cinnabarinic acid, this pathway likely acts as a consumable extracellular reductant pool produced at the high bioenergetic cost of catabolizing tryptophan. *Rhodanobacter* therefore layers a costly, single-use extracellular reductant onto metabolic iron-sparing and xenosiderophore scavenging, reserving self-supplied reduction for severe iron limitation when exogenous chelators fail.

## Introduction

Microorganisms in extreme environments must constantly adapt by balancing exposure to chemical stressors with the essential need to acquire nutrients for survival. This balancing act is especially acute in the subsurface of the US Department of Energy (DOE) Oak Ridge Reservation (ORR) in Oak Ridge, Tennessee, where historical uranium processing at the Y-12 site generated a complex contamination profile characterized by nitric acid, radionuclides, and diverse heavy metals (Moon et al., 2020). In addition to this toxicity, geochemical analyses of the ORR reveal severe micronutrient limitations across the site: sequential extractions of subsurface sediment reveal that the bioavailable pools of both iron and phosphate are severely depleted compared to pristine background sites (Thorgersen et al., 2023). Under this unique combination of constraints at the ORR, its microbial community features a dominance of denitrifying bacteria from the genus *Rhodanobacter*, which comprise up to 82% of the microbial community at the most contaminated wells (Carlson et al., 2019; Green et al., 2012). The mechanisms enabling *Rhodanobacter* dominance, along with the physiological traits distinguishing isolates across chemically distinct wells, remain incompletely understood. Previous studies have focused on *Rhodanobacter*’s heavy metal resistance and denitrification abilities (Carlson et al., 2019; Green et al., 2012), demonstrating high tolerance to metal toxicity, yet correlative analyses have not directly linked metal resistance gene content to relative abundance across the site, suggesting that additional selective pressures such as micronutrient scarcity may shape community structure.

Iron is an essential component for many metabolic processes in the cell, yet its vast majority exists in an insoluble ferric form. Iron availability shapes microbiomes across environments, including groundwater, root soil, and the gut (Choi & Bessman, 2025; Gu et al., 2020), and is an area of interest for microbiome editing and control (Choi & Bessman, 2025). Understanding this selective pressure is particularly crucial at the ORR, where low pH and high heavy-metal loads exacerbate cellular iron starvation: ferrous iron must compete directly with abundant divalent and trivalent metal cations for shared uptake transporters and metalloprotein binding sites (Goff et al., 2023), analogous to the metal-and acid-driven depletion of bioavailable molybdenum previously documented at this site (Ge et al., 2019). Because the majority of the extractable iron at the ORR is locked in ferric oxides or crystalline forms, its resident microbiota face functional iron starvation. This is compounded by the high nitric acid at the site, which leads to an “iron-nitrate bottleneck”; high nitrate stimulates bacterial denitrification via iron-costly enzymes such as nitrate reductases, while maintaining the oxidizing conditions that favor the formation of insoluble iron complexes (Li et al., 2022). Thus, the aim of this study was to examine how iron limitation contributes to microbial selection dynamics at the ORR.

Because of life’s near-universal need for iron, there are several canonical strategies for microbial iron acquisition, including membrane-bound iron transporters, natural products such as siderophores, and membrane-bound cytochromes for dissimilatory iron reduction. To determine which of these pathways *Rhodanobacter* deploys, we mined our collection of 37 *Rhodanobacter* genomes (36 isolated from the ORR plus one reference strain) for iron-acquisition genes and reconstructed the regulon of the ferric uptake regulator (Fur), a repressor which typically complexes with free ferrous iron and binds to specific promoter regions to prevent transcription under iron-replete conditions in most Gram-negative bacteria (Carpenter et al., 2009). Across all 37 genomes, we noted a strong presence of siderophore uptake and ferrous iron transport signatures, but failed to identify siderophore biosynthesis genes, or any independent mechanisms of ferric iron acquisition. These findings suggest that *Rhodanobacter* is an iron “cheater,” relying on siderophores produced by other organisms. Avoiding the cost of siderophore production is advantageous and a recognized strategy in microbial ecology, but it raises a question: how does a genus sustain iron acquisition through cheating when it occupies up to 82% of the community and lacks a reliable pool of primary producers?

To address this paradox, we integrated comparative genomics, metabolomics, and functional genomic profiling across *Rhodanobacter* strains isolated from the ORR and found that when exogenous siderophores are unavailable, *Rhodanobacter* strains increase secretion of their own extracellular reductant. Specifically, iron starvation induces the secretion of redox-active tryptophan metabolites, most consistently 3-hydroxyanthranilic acid (3-HAA), which enables reduction of insoluble ferric iron and ferrihydrite-coated particles. Disrupting upstream and downstream enzymes in the kynurenine pathway altered survival under low iron, confirming that metabolic flux toward these secreted catabolites is adaptive during iron deprivation. Functional fitness profiling (RB-TnSeq) further revealed how this self-supplied strategy fits into a broader, graded stress response: moderate iron restriction favors metabolic iron-sparing and xenosiderophore uptake, whereas severe starvation additionally requires a MarR-regulated tripartite efflux pump (predicted to sense and export accumulating aromatic intermediates), alongside an Ftr1-family system for ferrous iron import. The MarR regulator was predicted by structural docking to bind aromatic compounds at its effector binding pocket, suggesting that efflux is de-repressed by the accumulation of these compounds. *Rhodanobacter* therefore does not depend on a siderophore pool it cannot produce; instead, it manufactures and exports a consumable reductant and recovers the ferrous iron that the reductant releases, an extracellular 3-HAA secretion strategy not previously recognized in prokaryotes.

## Results

### Depth-integrated geochemical re-analysis reveals that extractable ORR iron is dominated by reducible oxide phases

Iron is a vital trace element, yet in subsurface environments it predominantly exists as an inaccessible ferric Fe^3+^ form, or within insoluble minerals such as hematite, goethite, or ferrihydrite (Y. Wang et al., 2011). While bulk ICP-based elemental analyses show elevated total iron concentrations in contaminated groundwater (Moon et al., 2020), and sediment analyses reflect considerable total iron reservoirs (28,000 mg/kg; Thorgersen et al. 2023), aggregate elemental totals cannot distinguish between oxidation states, mineralogical phases, or biologically accessible fractions. To define the mineralogical forms of iron available to the resident *Rhodanobacter* populations across the ORR plume, we re-analyzed and depth-averaged sequential chemical extraction profiles from an upgradient background borehole (EB271) and a contaminated borehole downgradient of the former S3 ponds (EB106) (Thorgersen et al., 2023; Figure 1A-B). In this extraction scheme, sediment samples were treated with progressively stronger leaching reagents: (1) a weak acetic acid wash to liberate the bioavailable phase, (2) a reducing agent to release iron bound to amorphous and poorly crystalline iron oxides and oxyhydroxides, and (3) an oxidizing agent to solubilize iron bound to organic matter and sulfides. The residual, non-extractable fraction was obtained via microwave-assisted digestion in 100% nitric acid.

**Figure 1:**
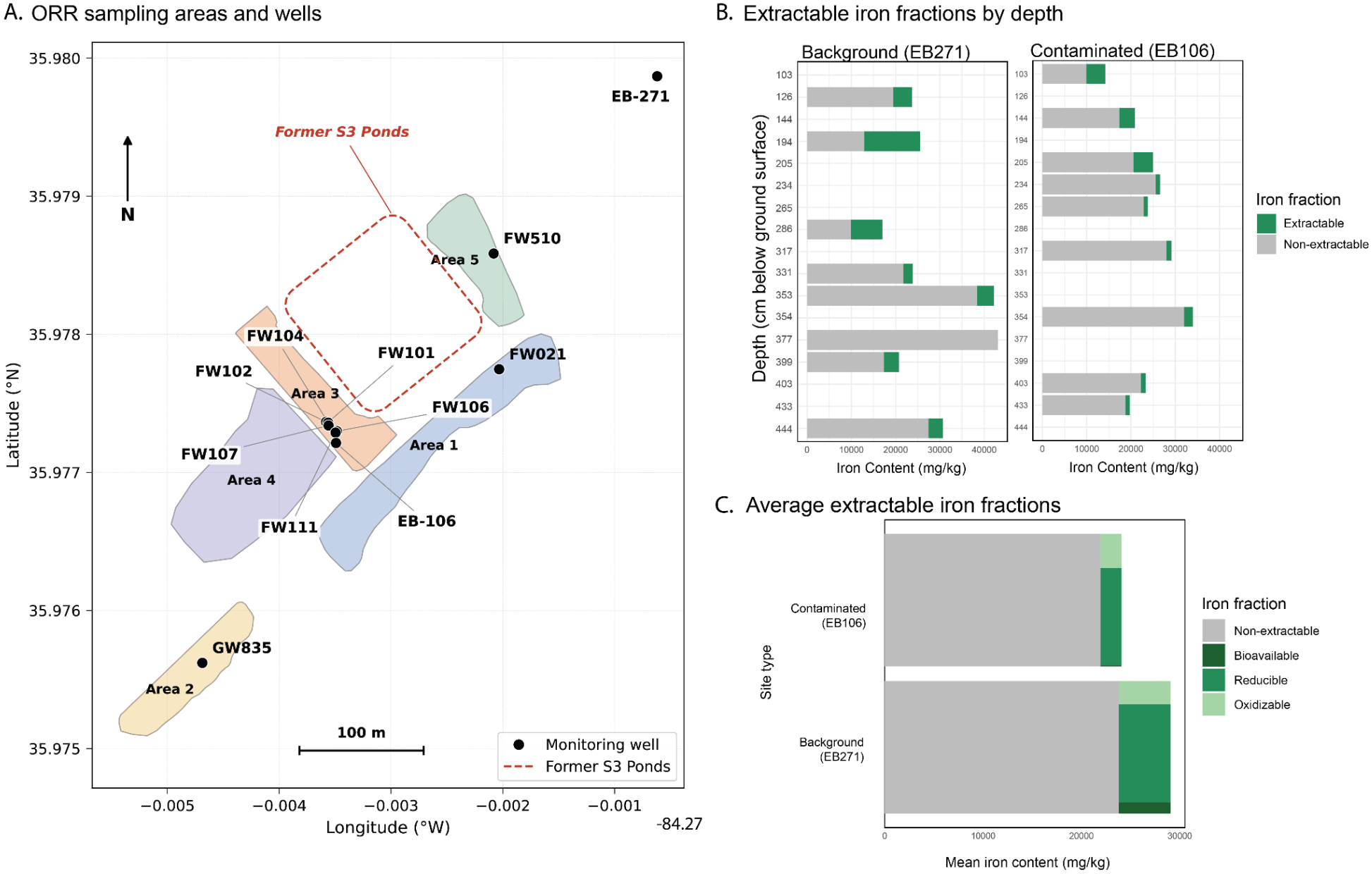
Bioavailable iron is lower at contaminated vs. background sites. Data are adapted from Thorgersen et al., 2023. **(A)** Overview of the sampling areas relative to the former S3 ponds, which are the source of the contaminant plume. Thorgersen et al. analyzed sediment boreholes EB271, a non-contaminated site upgradient of the former S3 ponds, and EB106, a contaminated site immediately downgradient, via sequential chemical extraction. Additional sampling wells are also shown to contextualize the Rhodanobacter genomes used in this study. **(B)** Extractable vs. non-extractable iron fractions by depth. Samples up to 500 cm below ground surface (bgs) were used for comparison, since the deepest background well sampled was 444 cm. **(C)** The average extractable iron across depths is lower at the contaminated site (8.96%) compared to the pristine background (18.2%). Sequential extraction of each extractable fraction further separated the “total extractable” iron into bioavailable, oxidizable, and reducible fractions. The bioavailable iron fraction was lower in the contaminated fraction, occupying 0.85% of the extractable fraction compared to the 8.53% of extractable fraction at the background site.

Across comparable depths (<500 cm below ground surface) in the Thorgersen et al. (2023) dataset, total extractable iron accounts for only 8.96% of total sediment iron at the contaminated site (vs. 18.2% at the background site), with the vast majority locked in refractory crystalline lattices (Figure 1B-C). Within the extractable fraction at the contaminated site, immediately bioavailable iron was severely depleted at 0.85%, nearly ten-fold lower than the 8.53% available at the background site, whereas 73.4% required a reducing agent to solubilize (Figure 1C, Table S1). Phosphorus showed a parallel partitioning in the contaminated sediment, with only 1.5% bioavailable and 85.8% extractable by a reducing agent (Thorgersen et al., 2023). Together with nitrate-driven oxidizing conditions and oxyanion precipitation (Ge et al., 2019), these published geochemical distributions establish that *Rhodanobacter* at the ORR face severe Fe^2+^ scarcity and must access reducible ferric oxides to meet their cellular iron demands.

### *Rhodanobacter* genomes encode ferrous iron importers and xenosiderophore receptors but lack endogenous ferric iron acquisition systems

To assess for iron acquisition genes in *Rhodanobacter*, we mined the genomes of 37 *Rhodanobacter* isolates, including 36 isolates across 9 wells at the site, plus one non-ORR isolate for comparison (Figure 2A, Table S2). Phylogenetic reconstruction of the 37 quality-filtered assemblies revealed two key features of the dataset (Figure 2A). First, the non-ORR soil isolate *Rhodanobacter sp.* OK091, a Populus-associated soil ecotype isolated outside the contaminant plume, nests internally within a tree rather than forming a basal outgroup, indicating that ORR isolates do not constitute a single monophyletic clade separate from terrestrial soil strains. Second, 13 out of the 15 isolates from FW106-PBR collapse into four near-identical clonal clusters, alongside three additional multi-strain clusters across other wells. Single-linkage clustering of the 37 assemblies at a >0.9 Jaccard similarity threshold condenses this cohort into 23 distinct lineages (7 multi-strain clusters encompassing 21 isolates, plus 16 singletons; Table S2). To avoid inflating prevalence estimates, we report both isolate-level (n=37) and dereplicated lineage-level (n=23) counts below.

**Figure 2:**
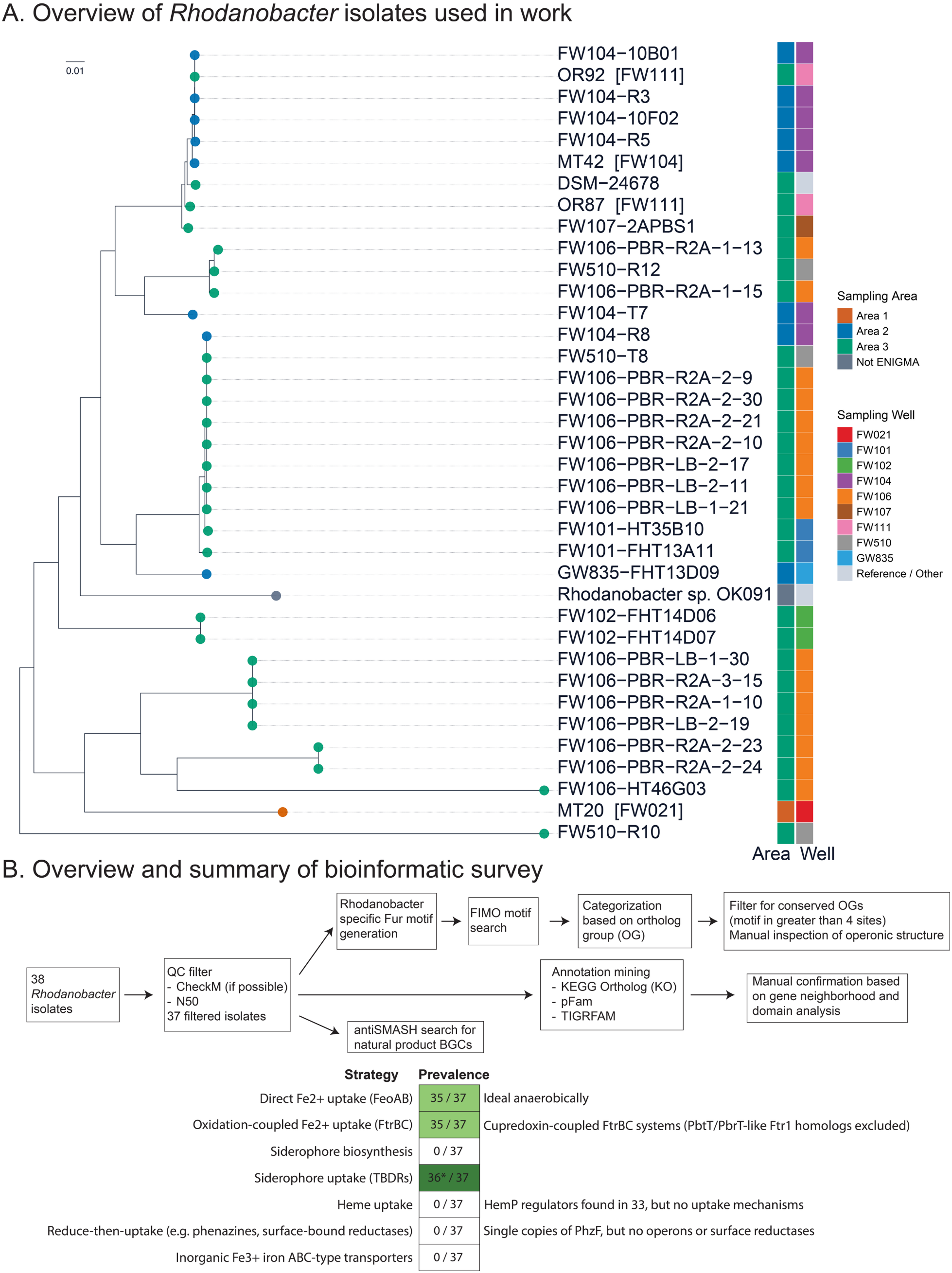
Rhodanobacter genomes at the ORR contain signatures for ferrous iron uptake and siderophore piracy, but no mechanisms for independent Fe^3+^ uptake. **(A**) Maximum-likelihood phylogeny of 37 quality-filtered Rhodanobacter genomes (36 from the ORR, plus 1 background strain OK091, isolated from Tennessee soil outside the ORR). Nucleotide sequences of 12 single-copy bacterial housekeeping genes (rpoB, rpoC, gyrB, gyrA, recA, dnaK, atpD, pyrG, lepA, groL, rpoD, and nusA) were aligned to the R. denitrificans DSM-24678 reference sequences, trimmed of positions with >10% gaps or ambiguous bases, and concatenated into a 26,247 bp matrix. The tree was inferred by maximum likelihood under the GTR+G4+I substitution model in phangorn (with nearest-neighbor interchange branch swapping) and midpoint-rooted. Colors to the right indicate the ORR sampling area, along with its specific source well. (B) Overview of our bioinformatic search strategy and summary of findings. Genomes were filtered for quality based on CheckM data where possible, and on N50 otherwise. For strains with multiple genomes, a representative assembly with the highest read quality and fewest contigs was chosen for search. Several annotation-based search layers were then applied, along with Fur regulon and antiSMASH biosynthetic gene cluster (BGC) mining. We found signatures for siderophore uptake (36/37 strains [22/23 dereplicated lineages]) and Fe^2+^ uptake (35/37 isolates [21/23 lineages] for direct uptake via FeoAB, and 35/37 isolates [22/23 lineages] for oxidation-coupled uptake, totaling 37/37 isolates and 23/23 lineages across both systems), but no signatures for ferric iron uptake or chelation.

We applied a three-tiered bioinformatic workflow: (1) sequence-profile searches cross-referencing KEGG ortholog, Pfam, and TIGRFAM annotations, (2) motif scanning for ferric uptake regulator (Fur) regulated genes, and (3) antiSMASH to identify biosynthetic gene clusters (BGCs) encoding siderophores or phenazines. Single-domain annotation searches are often general, and as a result, misleading. For example, TonB-dependent receptors (TBDRs) are often assigned as “siderophore receptors” while the gene neighborhood links it to vitamin B12 or non-iron metal transport. Individual siderophore biosynthesis cluster genes are also general, with functions like “condensation” or “adenylation.” To prevent misattributions, we verified all candidate loci with manual inspection of gene neighborhoods and integrated these results across all three layers. To reconstruct the Fur regulon, we first generated a *Rhodanobacter*-specific Fur-binding motif from 98 dereplicated NCBI *Rhodanobacter* genomes (filtered from 150 public assemblies) and then scanned all upstream promoter regions with this motif. Filtering these results for well-conserved sites yielded nineteen conserved loci with predicted Fur targets across the 37 *Rhodanobacter* isolates, composed of eleven polycistronic operons and eight monocistronic genes (Figure 2, Figure 3A, Tables S3-S4). The number of predicted Fur transcription factor binding sites (TFBSs) varied from 5 to 15 sites in each genome, with 12 TFBSs being the most frequent (Table S4). Using this framework, we classified iron-acquisition systems into seven major ferrous and ferric acquisition strategies (Figure 2B).

**Figure 3:**
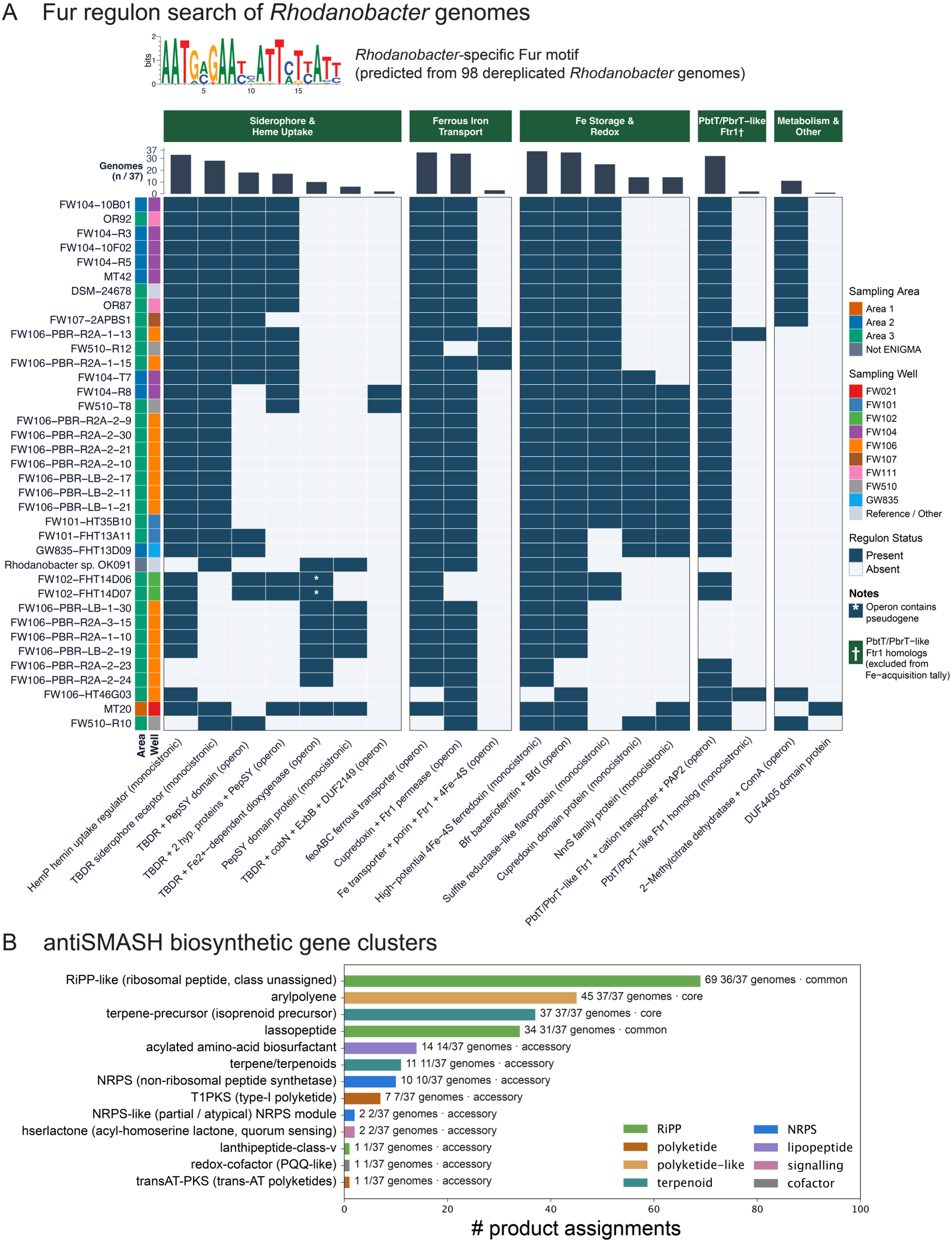
Results from Fur regulon and antiSMASH BGC searches. **(A)** Conserved Fur regulons across 37 Rhodanobacter isolates predicted using a Rhodanobacter-specific Fur motif derived from 98 dereplicated NCBI Rhodanobacter genomes. No strains contained any signatures for independent Fe^3+^ uptake. All strains contained signatures for siderophore uptake via TonB-dependent receptors, and for direct Fe^2+^ uptake via FeoAB and/or cupredoxin-coupled FtrBC systems (35/37 genomes), whereas Ftr1-family homologs fused to oxidase domains (Ftr1 + cation transporter + PAP2 and monocistronic Ftr1) were retained in the regulon map but classified as PbtT/PbrT-like heavy metal resistance systems. *While our search revealed only 36 strains with Fur-regulated TBDRs, closer inspection reveals that the final strain, FW106-HT46G03, had two predicted sites just below our [p-value = 1E-5] threshold (1.61E-5 and 1.22E-5). **(B)** Summary of antiSMASH biosynthetic gene cluster (BGC) predictions across the 37 genomes, showing an abundance of arylpolyene, terpene, and RiPP-like clusters, but no canonical siderophore or phenazine biosynthesis clusters.

Our combination of annotation searches and Fur regulon analyses revealed that *Rhodanobacter* genomes are universally equipped for ferrous iron import, though domain curation and synteny analysis were required to separate true iron permeases from homologous heavy-metal resistance systems. Thirty-five out of 37 genomes (21/23 dereplicated lineages) encoded at least one copy of the ferrous iron transporter FeoAB under Fur regulation (Figure 2B, Figure 3A). Initially, our KEGG annotation search for FeoB (K04759) resulted in all 37 genomes having the *feoAB* genes, whereas Pfam and TIGRFAM detected it in only 35 (Figure S1). Closer inspection showed that K04759 mis-annotated the ribosome biogenesis GTPase Der as FeoB, so we excluded them as false positives. This exclusion was corroborated by our Fur motif search, which only implicated 35 *FeoB* genes (Figure 3A), demonstrating the value of our multi-layered approach. The *feoABI* operons found were most similar to the characterized ferrous iron transport operon in *Stenotrophomonas maltophilia* (Liao et al., 2022).

In addition to direct import via FeoAB, we also screened for oxidation-coupled ferrous iron uptake systems, identifying 95 total Ftr1/EfeU-family genes in the dataset across the 37 genomes. However, domain architecture and gene neighborhood analysis revealed that these homologs are actually divided into two distinct functional classes rather than a single EfeUOB-like system. The first class comprised genes encoding compact permeases (<300 amino acids) co-transcribed with genes encoding cupredoxin-domain electron transfer partners (Figure 3A). Rather than the canonical *E. coli* EfeUOB, which lacks a cupredoxin, these systems are more closely homologous to the *Bordetella* FtrABC ferrous iron transport system, in which a periplasmic iron-binding protein (FtrA) and cupredoxin-like ferroxidase (FtrB) couple Fe^2+^ oxidation to import via the FtrC permease. The first conserved locus (Fe^2+^ transporter + porin + FtrC + 4Fe-4S; present in 4/37 genomes) encodes a periplasmic protein sharing 62% amino acid identity with *Bordetella* FtrA alongside a putative metal-specific outer membrane porin, suggesting potential horizontal acquisition from *Betaproteobacteria*. The second, more widespread locus (Cupredoxin + FtrC permease; present in 32/37 genomes) encodes the FtrB cupredoxin and FtrC permease without an adjacent periplasmic binding protein in the operon, though a secreted protein encoded downstream, which is strongly co-fit with the cupredoxin, likely fulfills this periplasmic role. Collectively, 35 out of 37 genomes (22/23 dereplicated lineages) encoded at least one of these bona fide cupredoxin-coupled FtrBC ferrous iron uptake systems (Figure 2B, Figure 3A, Table S4).

The second class of Ftr1-family proteins, comprised of the Ftr1 + cation transporter + PAP2 operon (present in 31/37 genomes) and a monocistronic Ftr1 locus (present in 4/37 genomes) was retained in our Fur regulon catalog (Figure 3A), but was excluded from our tally of iron-acquisition systems due to its distinct domain architecture and genomic context. Unlike canonical FtrC permeases, these larger transporters possess two additional C-terminal domains: a cytochrome c domain and a cbb3-type cytochrome c oxidase domain. Because EfeU and Ftr1 family permeases require a redox partner to oxidize extracellular ferrous iron, these C-terminal redox domains superficially resemble an EfeUO fusion, as observed in *Rhodobacter* (Zappa & Bauer, 2013). However, sequence analysis showed that this cluster of genes shared greater sequence similarity to the ILT-family lead-resistance transporters PbtT and PbrT rather than to characterized iron permeases. Moreover, the transporter gene is co-transcribed with genes encoding CzcD-family cation efflux transporter and a PAP2-family phosphatase, mirroring the functional pairing in *Cupriavidus metallidurans CH34*, which uses a P-type ATPase (PbrA) and PAP2 family protein (PbrB) to export and precipitate lead (Hynninen et al., 2009). Thus, we conservatively classified these loci as heavy-metal-associated systems rather than as dedicated iron importers, though their conserved Fur regulation suggests a role at the intersection of metal homeostasis and iron starvation. Notably, *Rhodanobacter sp.* OK091 was one of only five genomes lacking these fused Ftr1/EfeU-family paralogs, alongside four FW106-PBR assemblies (for which incomplete draft contiguity cannot be ruled out).

Notably, the two genomes that lacked FtrBC iron transporters (FW102-FHT14D06 and FW102-FHT14D07) both encoded FeoAB, ensuring that every genome in our search cohort maintained at least one dedicated ferrous iron import pathway (Figure 3A).

In contrast, applying pathway-level diagnostic gating across all seven acquisition strategies revealed no complete systems for independent inorganic Fe^3+^ transport, phenazine synthesis, or endogenous siderophore production (Figure 2B, Figure S1). Our single-domain searches initially flagged partial or accessory hits across all 37 genomes, underscoring the necessity of neighborhood and multi-subunit gating. For example, although our KEGG annotation layer initially identified a single ABC transporter permease subunit (K02011) and an ABC transporter substrate-binding protein (K02012) in the strain MT20, this locus lacked an ATP-binding subunit and was therefore ruled out as a plausible mechanism for complete ferric iron import (Figure 2B, Figure S1). Similarly, HemP hemin uptake regulators appeared in 33 genomes and standalone PhzF homologs appeared in single copies, yet no genome encoded downstream heme transport machinery or complete phenazine biosynthetic operons (Figure 2B, Figure 3B). For siderophore biosynthesis, pre-gate domain profiling detected candidate tailoring or accessory signatures across all 37 genomes, comprising 20 potential tailoring enzymes (FhuF and Lys_Orn_oxgnase), but targeted searches yielded zero bona fide NRPS-independent siderophore (IucA/IucC) synthetases. Finally, while antiSMASH identified 234 BGCs across the 37 genomes, which encoded a variety of products, including arylpolyenes and lassopeptides, none encoded any phenazine biosynthesis clusters (Figure 3B). Manual inspection of the ten identified NRPS products confirmed that all the predicted monomers were standard proteinogenic amino acids or malonyl extenders, with no moieties for iron chelation (catecholate, hydroxamate, salicylate, or β-hydroxyaspartate), which would be required to produce a siderophore backbone.

Despite lacking siderophore biosynthesis, *Rhodanobacter* genomes exhibited widespread Fur-regulated signatures of siderophore uptake alongside iron-storage and stress-adaptation pathways (Figure 3A). TBDR genes were the most widespread Fur targets, appearing in 36 of the 37 regulons (22/23 dereplicated lineages, with as many as four TBDR genes in some), and two sub-threshold Fur sites in the 37^th^ strain, FW106-HT46G03 (Figure 3A). These TBDRs belonged to two families: COG4774 containing outer membrane receptors for monomeric catechols (52 TBDR genes in two conserved loci) and COG1629 containing ferrichrome-iron receptors and other outer membrane receptor proteins for iron transport (41 TBDR genes in three conserved loci). Over half of the predicted Fur-regulated TBDRs are co-transcribed with either PepSY domain proteins related to integral membrane siderophore reductase FoxB or iron-dependent dioxygenase proteins, which likely promote the release of iron from exogenous siderophores by reducing it to Fe^2+^ in the periplasm (Figure 3A).

Additional highly conserved Fur targets (found in >85% of regulons) included the bacterioferritin operon *bfd-bfr* and a high-potential [4Fe-4S] ferredoxin gene, while less conserved (60-90% regulons) Fur targets included the RNA-binding regulatory protein HemP, a membrane iron-flavoprotein similar to a flavoprotein subunit sulfite reductase (Figure 3A). In 13 ORR *Rhodanobacter* genomes, Fur sites were also identified upstream of the *nnrS* gene and a monocistronic cupredoxin protein. The NnrS protein in *V. cholerae* protects the cellular iron pool from the formation of dinitrosyl iron complexes (Stern et al., 2013), thus linking iron homeostasis with nitrosative-stress tolerance. Although the *nnrS* gene is highly conserved in *Rhodanobacter*, candidate Fur TFBSs in many of the remaining genomes scored below our significance cutoff.

Finally, a conserved member of the Rhodanobacter Fur regulons not related to iron transport was an operon encoding homologs of 2-methylcitrate dehydratase and phosphosulfolactate synthase. These operons are only sporadically observed in Proteobacteria, but they are more common in Bacillota and Actinomycetota. A similar operon in *Corynebacterium glutamicum* is upregulated under iron-limiting conditions in a DtxR-dependent manner (Küberl et al., 2020). Since accumulation of methylcitrate is lethally toxic for bacterial cells (Dolan et al., 2018), increased expression of the 2-methylcitrate dehydratase homolog in Rhodanobacter may compensate for diminished activity of iron-dependent enzymes of the methylcitrate cycle under iron starvation.

Taken together, our genomic catalog indicates that *Rhodanobacter* encodes Fur-regulated pathways for direct and oxidation-coupled uptake of bioavailable ferrous iron alongside xenosiderophore uptake, while lacking the biosynthetic machinery required for endogenous siderophore production or independent ferric iron acquisition (Figure 2B, Figure 3).

### *Rhodanobacter* strains release a visually distinct redox-active metabolite (RAM) under iron limitation that reduces and mobilizes solid-phase ferric iron

To evaluate strain-specific sensitivity to iron depletion, we grew four different *Rhodanobacter* isolates from 2 different wells in Northen Lab Defined Medium (NLDM) across a gradient of FeSO_4_ concentrations (3.6 µM to 0.0563 μM in 2-fold dilutions, plus a minimal zero-iron control containing trace background iron; see methods). Growth sensitivity and secretome pigmentation varied markedly across strains, with the threshold for yellow pigment accumulation closely tracking each isolate’s susceptibility to iron deprivation (Figure 4A-B). Specifically, *R. thiooxydans* FW510-R12 was the most susceptible, exhibiting growth impairment below 0.45 μM FeSO_4_ and initiating yellow pigment secretion at this threshold, whereas FW104-MT42 was the most tolerant, maintaining robust growth across intermediate dilutions and secreting pigment only under severe iron restriction, with FW104-10B01 and FW510-T8 displaying intermediate thresholds (Figure 4A-B).

**Figure 4:**
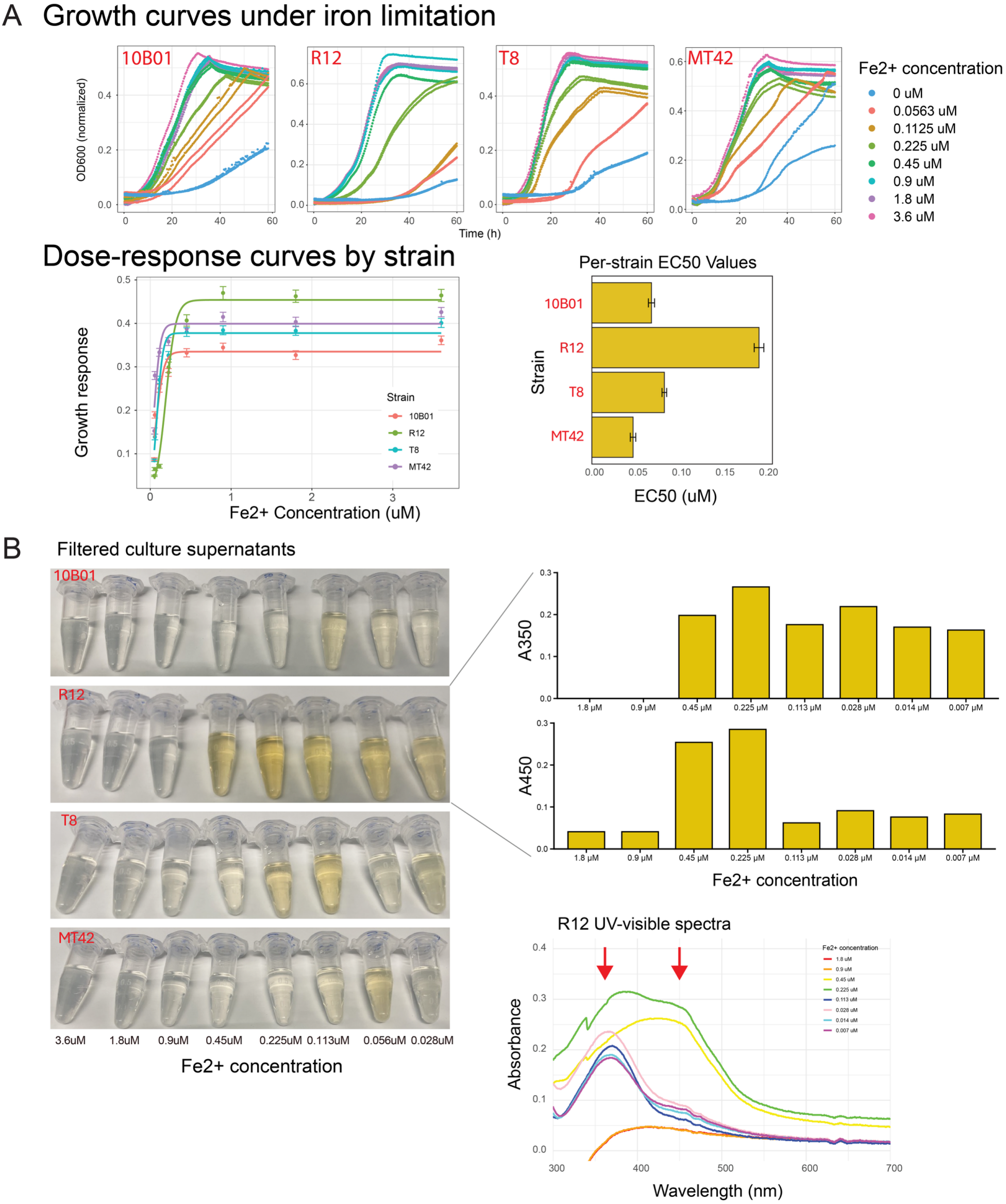
Rhodanobacter strains have variable iron demands and secrete a visibly distinct pigment at their iron demand thresholds. **(A)** Rhodanobacter strains FW104-10B01, FW510-R12, FW510-T8, and FW104-MT42 are variably resistant to iron deprivation. Growth assays were performed in serial dilutions of iron in NLDM, and dose-response curves were fitted onto a logistic curve to produce EC-50 values. Detailed values are included in Table S5. **(B)** The per-strain EC-50 values correspond to earlier secretion of a pigmented supernatant. The supernatant showed two absorbance peaks at 350 nm and ∼420-450 nm, and absorbance values at 450 nm roughly corresponded to the visual intensity of yellow pigmentation in the supernatant.

Fitting logistic curves across the dilution series corroborated this phenotypic ordering, yielding relative EC50 estimates ranging from 0.192 μM for FW510-R12 down to 0.0473 μM for FW104-MT42 (Figure 4A, Table S5). Spectrophotometric analysis of the FW510-R12 supernatants revealed two absorption maxima at ∼350 nm and ∼420 nm. This bimodal absorption profile is characteristic of conjugated, redox-active chromophores, such as canonical bacterial electron shuttles (e.g. oxidized flavins) or aromatic metabolites, suggesting that the secreted compound might function directly in extracellular iron mobilization (Chobot et al., 2015; Gómez-Piñeiro et al., 2022; McRose et al., 2023).

Prompted by the spectral characteristics typical of redox-active shuttles, we next screened low-iron culture supernatants for reduction activity using Ferrozine-based colorimetric assays. These supernatants exhibited ferric iron-reducing activity, yielding up to 620 µM Fe^2+^ in FW510-R12 and 302 µM Fe^2+^ in FW104-10B01 (Figure 5A-C). Prior characterization of 3-HAA in *Cryptococcus neoformans* established a maximal endpoint stoichiometry of 3 mol Fe^2+^ reduced per mole of 3-HAA at pH 6.0 (Nyhus et al., 1997). Based on this ratio, the yields from the *Rhodanobacter* FW510-R12 and FW104-10B01 supernatants correspond to an operational lower bound of ∼207 µM and ∼101 µM of 3-HAA-equivalent reducing capacity, respectively. Initial characterization indicated that the reducing agent was low molecular weight and soluble to some degree in both water and alcohol (methanol), readily passing through a 1 kDa polyethersulfone (PES) ultrafiltration membrane. Prompted by the subsequent LC-MS identification of 3-hydroxyanthranilic acid (3-HAA; detailed below), we confirmed that synthetic standards of 3-HAA (1 mg/mL, or ∼6.5 mM) reproduced this reduction capability at levels comparable to our 1 mM ascorbic acid positive control.

**Figure 5:**
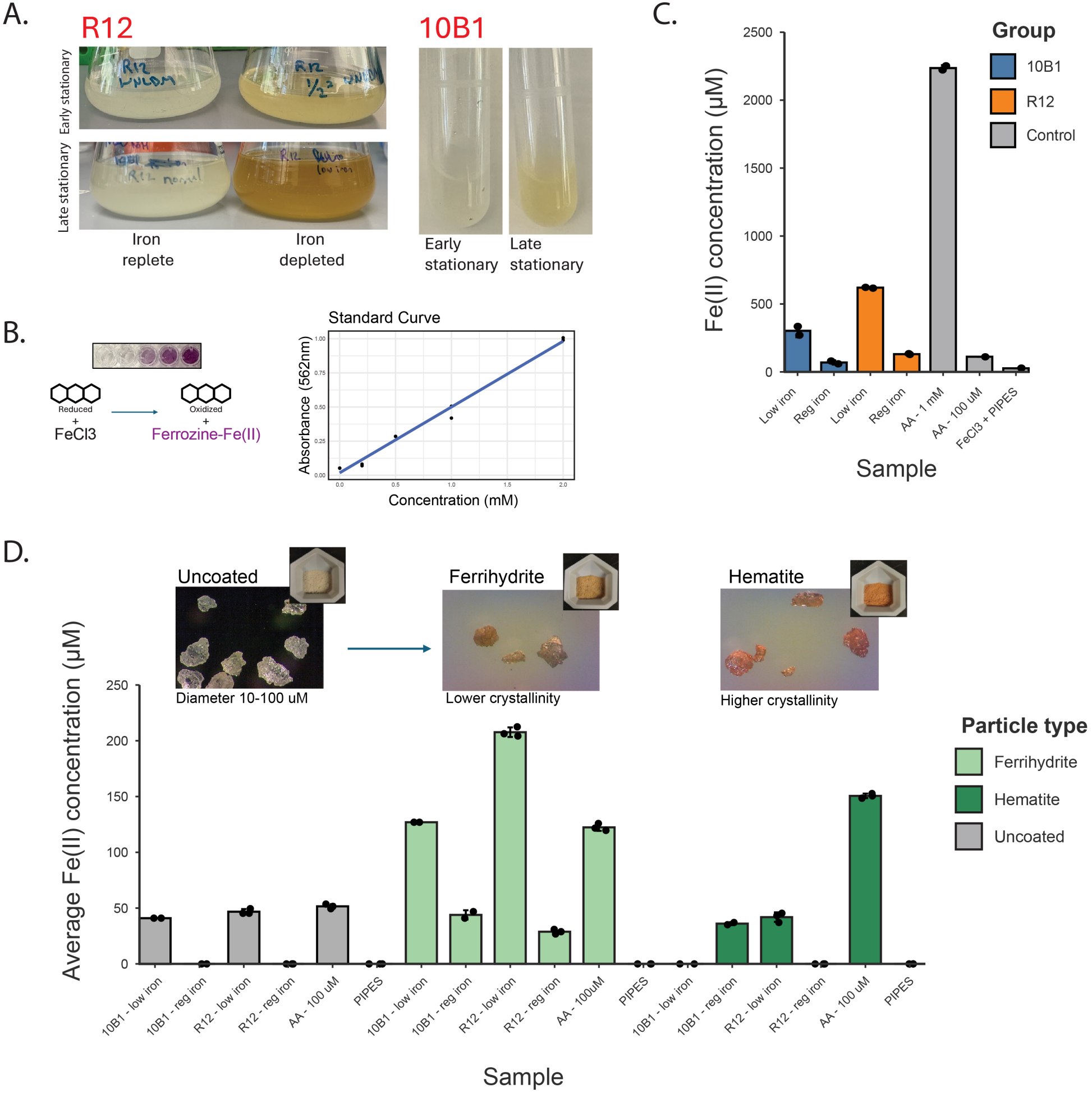
Supernatants from low iron grown Rhodanobacter strains release a redox-active compound that reduces ferric iron. **(A)** Phase-dependent accumulation of the redox-active compound in FW510-R12 (left) and FW104-10B01 (right). Visible accumulation of the yellow metabolite emerges in stationary cultures of Rhodanobacter grown in low iron. **(B)** To measure iron reduction, we used a Ferrozine assay (left), which is a colorimetric test for ferrous iron. The ferrozine reagent complexes with ferrous iron, resulting in a complex that absorbs at 562 nm. A standard curve of known FeCl_2_ concentrations (right) can then be used to generate a standard curve and calculate the reduced iron after introducing a redox-active compound to the ferrozine reagent. **(C)** Low-iron supernatants from FW104-10B01 and FW510-R12 can reduce dissolved FeCl_3_. We used 100 µM and 1 mM of ascorbic acid as a positive control and to demonstrate the assay range. FeCl_3_+PIPES was used as a negative control. **(D)** Low-iron supernatants from FW104-10B01 and FW510-R12 are able to reduce poorly crystalline iron oxides from ferrihydrite, but not hematite, coated sand particles. Raw data is available in Table S6 and the SI data folder.

We then evaluated whether this extracellular RAM could mobilize iron from solid matrices common at the ORR, a process observed in phenazines to mobilize iron from ferrihydrite (Mavrodi et al., 2025). We coated silica particles with either ferrihydrite (amorphous) or hematite (crystalline) particles and repeated the Ferrozine assay after incubating these particles with the supernatants for 12 hours. Low-iron supernatants successfully mobilized iron from ferrihydrite-coated particles, generating up to ∼205 µM of Fe^2+^ for FW510-R12 (more than four-fold above the 45 µM background measured on uncoated silica sand), whereas activity against crystalline hematite did not exceed the uncoated control (Figure 5D). These results suggest that the *Rhodanobacter* RAM selectively transfers electrons to poorly crystalline ferric iron solids, reducing and mobilizing insoluble Fe^3+^ into soluble Fe^2+^, the valence state targeted by *Rhodanobacter*’s dedicated ferrous iron importers.

### Iron limitation enriches secreted aromatic amino acids and tryptophan catabolites, specifically 3-hydroxyanthranilic acid (3-HAA)

To screen for potential redox-active candidate compounds, we passed culture supernatants from strains FW104-10B01 and FW510-R12 through 0.22 µm PVDF membrane filters and analyzed both unfractionated crude supernatants and fractionated extracts by untargeted LC-MS/MS alongside sterile media and extraction process blanks. Features exceeding the process-blank threshold were ranked by their log2 fold change in peak area from the iron-depleted vs. iron-replete samples. To provide an unbiased representation of the raw untargeted dataset without subjective pre-filtering, all library-matched features meeting this cutoff are displayed in figures 6 and 7. Feature-based molecular networking and spectral matching against the Global Natural Products Social Molecular Networking (GNPS2) library along with retention time comparison where possible with an in-house library of authentic standards revealed broad enrichment of alkaloids and tryptophan catabolites (Figure 6A). Because flavins also exhibit dual-band absorption near 350 and 450 nm and are well-known bacterial electron shuttles, we directly compared flavin and kynurenine abundances in the unfractionated supernatants. Whereas riboflavin and its photodegradation product lumichrome remained unchanged or slightly depleted under iron starvation (mean LFC of -0.13 and -0.35, respectively), 3-hydroxyanthranilic acid (3-HAA), an intermediate in the kynurenine pathway of tryptophan catabolism, was enriched nearly eight-fold (mean LFC 2.99) and ranked among the top 20 enriched features in both isolates (Figure 6B-C, Table S8). Although riboflavin co-eluted modestly in the preparative C18 fraction (MSI level 1, mean LFC = 1.35, Table S9), our subsequent disruption of tryptophan 2,3-dioxygenase (tn::TDO) completely abolished both the yellow pigmentation and the dual-band UV-visible spectrum (Figure 8B), ruling out flavins as the primary chromophore.

**Figure 6:**
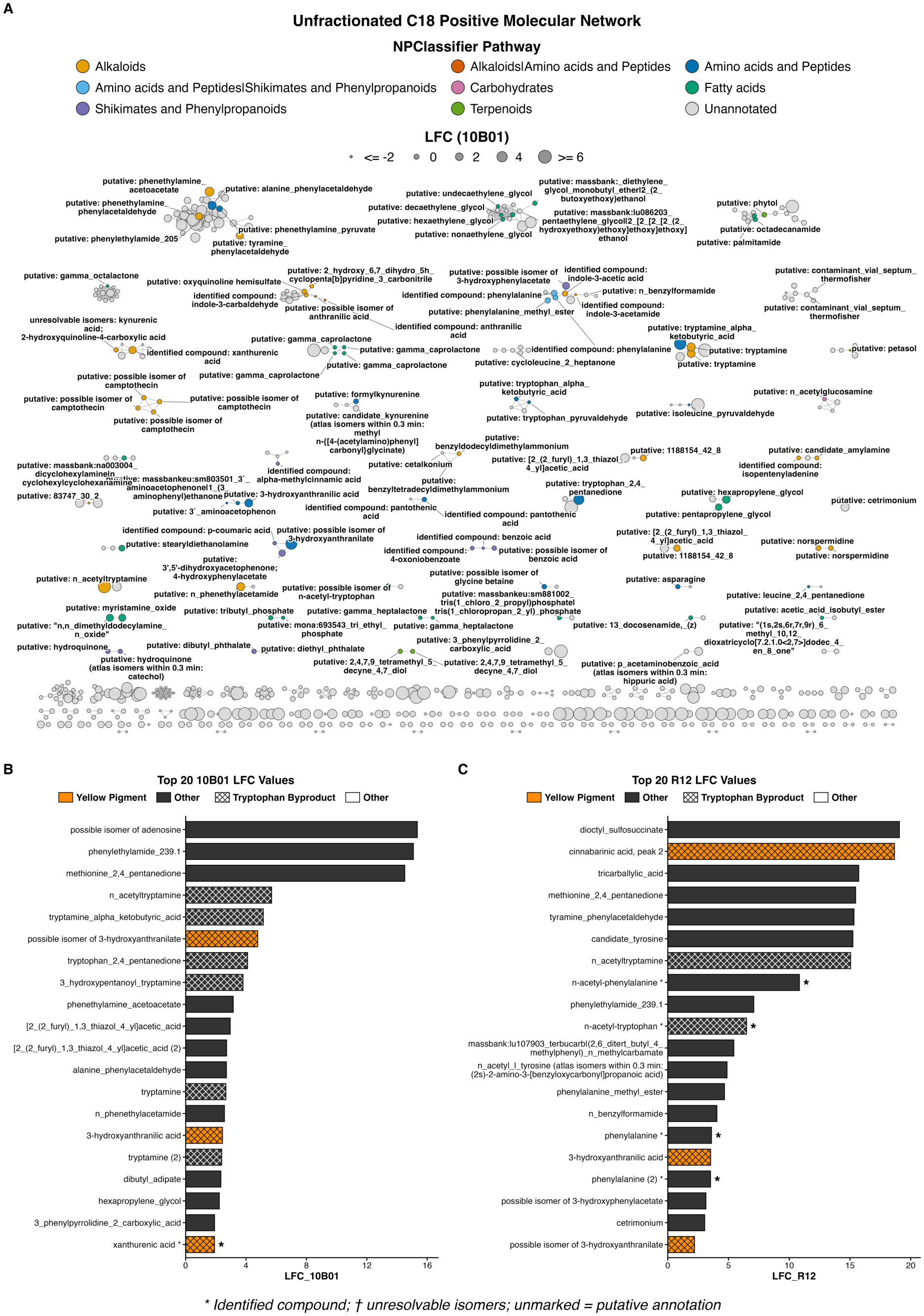
LC-MS/MS reveals enrichment of tryptophan metabolism pathway metabolites under low-iron conditions in strains FW104-10B01 and FW510-R12. LC-MS/MS analysis was performed on supernatants from strains FW104-10B01 and FW510-R12 cultured in both low and higher iron conditions. Spectral matching, feature based molecular networking in GNPS, and internal RT libraries were used to annotate features as described in the methods (identified annotations are validated with both spectral matching and retention time whereas putative annotations are based on either spectral matching or retention time similarity to standard). Enrichment is defined as the log fold change (LFC) of peak area for low-iron vs. regular-iron supernatants. To provide an unbiased overview of the untargeted dataset, all library-matched features exceeding the extraction process-blank threshold are shown without any post-hoc removal. Raw data for this is available in the supplementary data package. **(A)** Molecular network of library-matched compounds and their enrichment values. Graph edges reflect spectral similarity, and node sizes reflect average fold change in low vs. replete iron conditions. Compound names were run through the NPClassifier API for pathways. Singletons were removed from the visualization, but the full compound list is available in Table S8. **(B)** Top 20 enriched compounds in FW104-10B01 supernatant included a putative match to 3-hydroxyanthranilic acid, along with several tryptophan metabolic intermediates. **(C)** Top 20 enriched compounds in FW510-R12 supernatant included putative matches to 3-hydroxyanthranilic acid, along with its degradation product, cinnabarinic acid.

**Figure 7:**
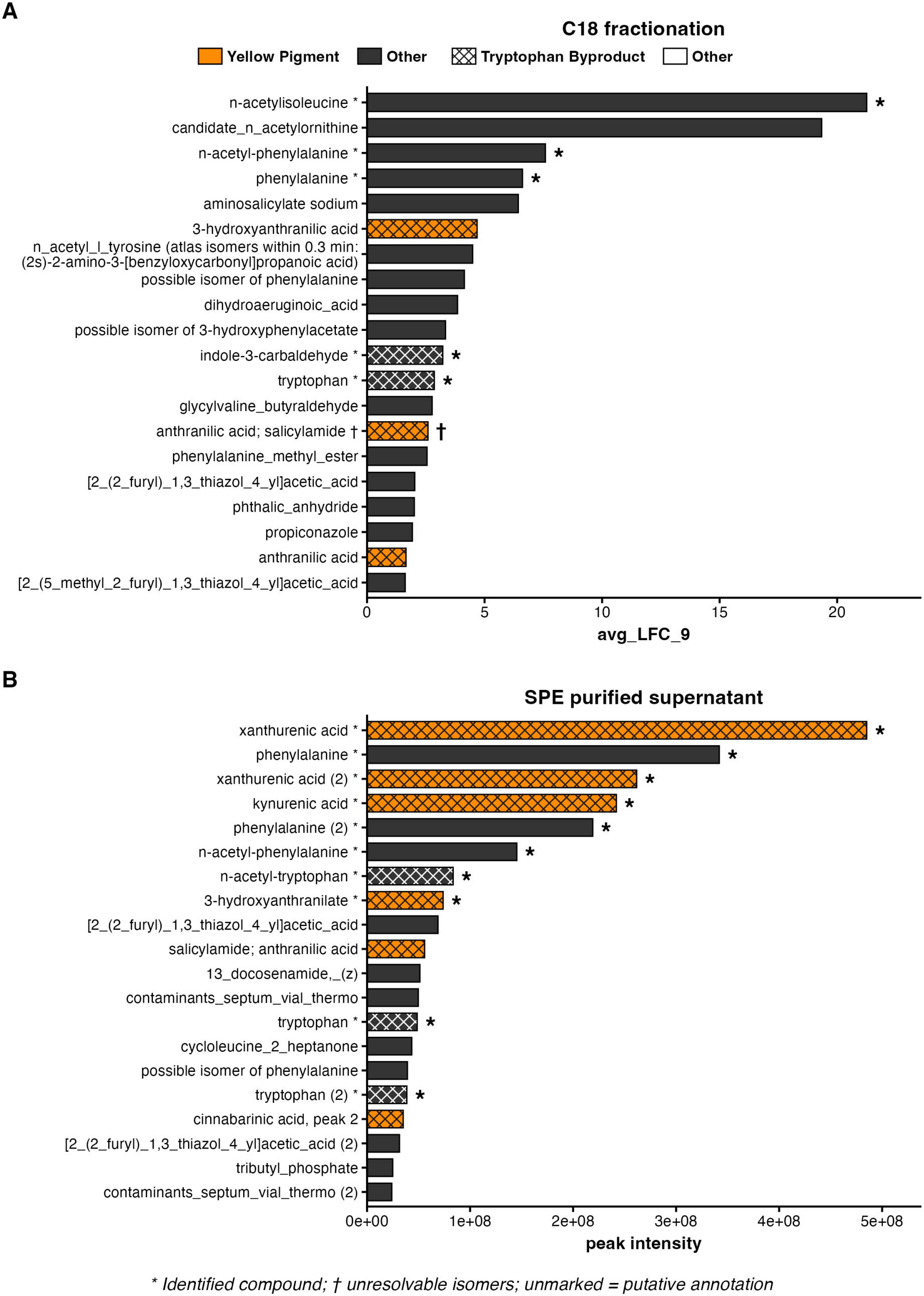
LC-MS/MS on fractionated supernatants further resolved tryptophan metabolites. **(A)** The 20 most enriched metabolites annotated by LC-MS/MS in visibly yellow fractions collected from preparative C18 HPLC of FW510-R12 supernatant. Full data is available in Table S9. **(B)** The 20 most intense metabolites following fractionation and concentration on a Bond Elut PPL SPE cartridge, enabling definitive retention-time and MS/MS confirmation of 3-hydroxyanthranilic acid. Full data is available in Table S10.

**Figure 8:**
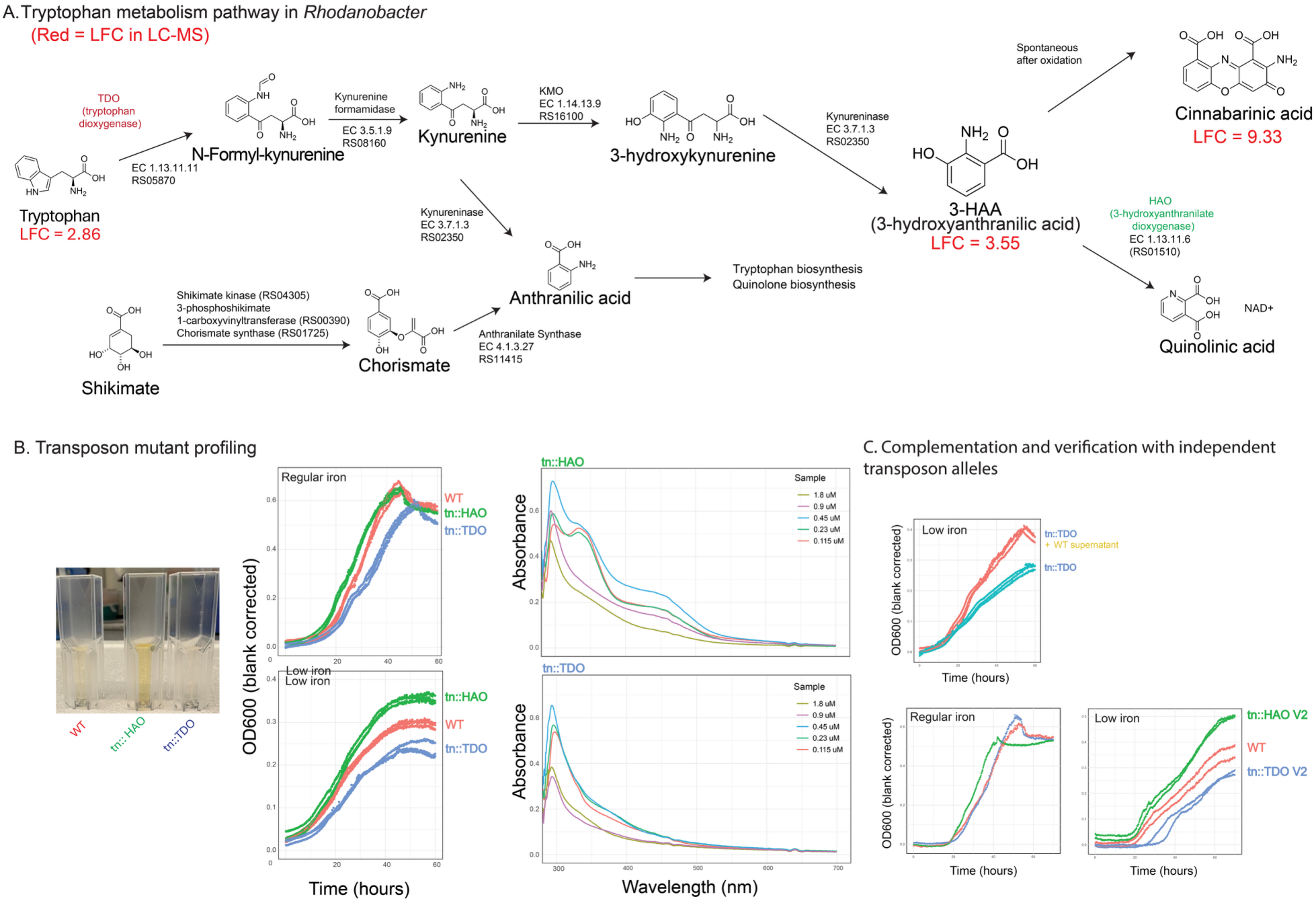
Genetic mutants directly implicate kynurenine-pathway catabolism in survival under low iron. **(A)** Several members of the tryptophan catabolic pathway were enriched in the untargeted LCMS. LFC values are depicted in red. KEGG Enzyme Commission (EC) numbers are displayed, along with the gene locus in strain FW104-10B01. **(B)** Selected transposon mutants for an upstream enzyme, TDO, and a downstream enzyme, HAO, were cultured in low iron. Relative to WT, the HAO mutant displayed an early hyper-accumulation of the metabolite, whereas the TDO mutant lacked any visible metabolite in the supernatant. Under regular iron, tn::TDO, tn::HAO, and WT displayed similar fitness, but under low iron, a growth advantage emerges for the tn::HAO strain and a fitness deficit emerges for the tn::TDO strain. HAO showed UV-vis peaks at ∼350 nm and ∼420-450 nm, whereas tn::TDO did not. **(C)** Validation and chemical rescue of the transposon mutant phenotypes. The tn::TDO fitness defect under low iron was rescued by spiking in filtered low-iron wildtype supernatant (top), and independent transposon insertion alleles for both TDO and HAO reproduced their respective low-iron growth phenotypes (bottom).

In FW510-R12, we observed a particularly strong enrichment for cinnabarinic acid, the spontaneous oxidative dimerization byproduct of 3-HAA (Figure 6C). By contrast, cinnabarinic acid was not detected in the crude supernatant of FW104-10B01. Because the auto-oxidation of 3-HAA to cinnabarinic acid is a concentration- and oxygen-dependent second order dimerization reaction (Christen et al., 1992; Manthey et al., 1990), the lower total yield in FW104-10B01 possibly kept spontaneous dimer formation below our LC-MS detection limit. Additional tryptophan and aromatic derivatives, including indoline and cinnamate derivatives, also showed elevated abundance, reflecting a widespread metabolic flux through the aromatic catabolic pathways under iron restriction (Tables S8-S10).

To further resolve the chemical composition of the yellow-pigmented supernatants, we fractionated and concentrated the exometabolome using C18 HPLC and Bond Elut PPL solid-phase extraction (SPE). Within the redox-active, yellow-pigmented C18 fractions, 3-HAA remained among the top enriched metabolites alongside tryptophan and anthranilic acid (Figure 7A). Concentrating the exometabolome via PPL SPE further improved detection sensitivity and chromatographic resolution, yielding high peak intensities and definitive MSI Level 1 confirmation (matched by retention time and MS/MS fragmentation to an authentic standard) of 3-HAA, alongside cinnabarinic acid, xanthurenic acid, and N-acetyl-tryptophan (Figure 7B).

Notably, within the PPL SPE fraction, xanthurenic acid and kynurenic acid exhibited roughly seven-fold and four-fold higher raw signal intensities than 3-HAA respectively, though due to differences in ionization efficiencies across structures, the LC-MS signal intensities may not directly correspond to relative abundances between the metabolites. Among the yellow compounds that were annotated, 3-HAA was the only metabolite found consistently enriched in the crude supernatant of FW104-10B01, the crude supernatant of FW510-R12, and in the yellow HPLC fractions of the FW510-R12 supernatant. Together, these untargeted and fractionated metabolomic profiles indicate that the distinct yellow pigmentation and bimodal UV-vis absorption (∼350 nm and ∼420-450 nm) of iron-starved supernatants reflects a composite mixture of secreted kynurenine-pathway metabolites rather than a single chromophore. Specifically, 3-HAA and xanthurenic acid contribute to the near-UV absorption band (350-365 nm), whereas the spontaneous oxidative dimerization of 3-HAA into the phenoxazinone pigment cinnabarinic acid accounts for the prominent visible absorption band at ∼420-450 nm and the progressive deepening of the pigment during late stationary phase (Manthey et al., 1990). This motivated our subsequent targeted genetic disruption of the kynurenine pathway (Figure 8A). Notably, kynurenine, N-formyl-kynurenine and 3-hydroxykynurenine are also yellow chromophores, though poor retention on our C18 chromatography prevented direct quantification of their relative contributions.

### Genetic and RB-TnSeq profiling link kynurenine-pathway flux, MarR-regulated efflux, and Fe^2+^ import to survival under iron starvation

We examined the potential genetic basis for this iron reduction activity through two strategies. First, because of the enrichment of tryptophan derivatives in the LC-MS data, we targeted the 3-HAA biosynthetic pathway using available strains from the arrayed FW104-10B01 transposon mutant library (Carlson et al., 2019); Figure 8A). We selected an indexed mutant for 3-hydroxyanthranilate 3,4-dioxygenase (HAO, LRK54_RS01510), the enzyme directly downstream of 3-HAA, and for tryptophan 2,3-dioxygenase (TDO, LRK54_RS05870), the committed upstream enzyme initiating kynurenine-pathway catabolism (Figure 8A). Other intermediate pathway enzymes were excluded because kynurenine 3-monooxygenase (KMO, LRK54_RS16100) was not represented in the indexed collection, and kynureninase (kynU, LRK54_RS02350) is catalytically promiscuous, acting at multiple branch points in the pathway (converting both kynurenine to anthranilic acid and 3-hydroxykynurenine to 3-HAA; Figure 8A), which would confound phenotypic interpretation. In low-iron conditions, we observed opposite phenotypic shifts in these two mutants: tn::HAO hyperaccumulated the yellow metabolite early, even under regular iron conditions, whereas tn::TDO lacked any visible pigment accumulation (Figure 8B). UV-visible spectroscopy of the supernatants showed a similar peak near 350 nm, and an emergent peak near ∼420-450 nm, similar to the observed peaks in supernatants from the wildtype strain under iron deprivation. Next, we grew these strains in regular and limited iron conditions to confirm that this phenotype was also linked to iron stress. We noticed that the fitness profiles were similar at regular iron concentrations, but that under limited iron, the TDO mutant had a fitness deficit, while the 3-HAO mutant outperformed the wildtype strain. To confirm that these phenotypes were directly caused by disruption of the tryptophan catabolic pathway rather than polar or secondary-site effects, we validated our findings in two ways. First, we tested a second, independent transposon insertion allele for each target gene (tn::TDO v2 and tn::HAO v2; Table S13), which reproduced their expected fitness deficit and advantage under low iron (Figure 8C). Second, we chemically rescued the tn::TDO growth defect by supplementing with filtered low-iron supernatant, which restored growth to WT levels (Figure 8C), confirming that the mobilized iron is biologically accessible to *Rhodanobacter*.

As a second, untargeted, genetic strategy, we also performed a randomly barcoded transposon mutant fitness screen using a previously constructed RB-TnSeq library in the FW104-10B01 strain (Chen et al., 2024). We performed this assay under two conditions: moderately depleted (0.06 µM FeSO4) and severely depleted (no iron added). Under severe depletion, the RB-TnSeq fitness data revealed purine salvage genes, a strong fitness defect for the Fur-regulated TBDR (LRK54_RS02435), a tripartite efflux pump (LRK54_RS16115-25), and one of the Fur-regulated PbtT-like Ftr1-family permeases co-transcribed with a cation efflux pump and PAP2 phosphatase (LRK54_RS17530) as critical for survival under iron depletion (Figure 9A). The efflux pump is located downstream of a MarR regulator, LRK54_RS16130, and its inner membrane transporter is annotated as an MFS-family permease (DHA2/EmrB-type). Based on the inner membrane annotation, along with homology-based searches, the complex is likely similar to the EmrAB-TolC complex in *E. coli*.

**Figure 9:**
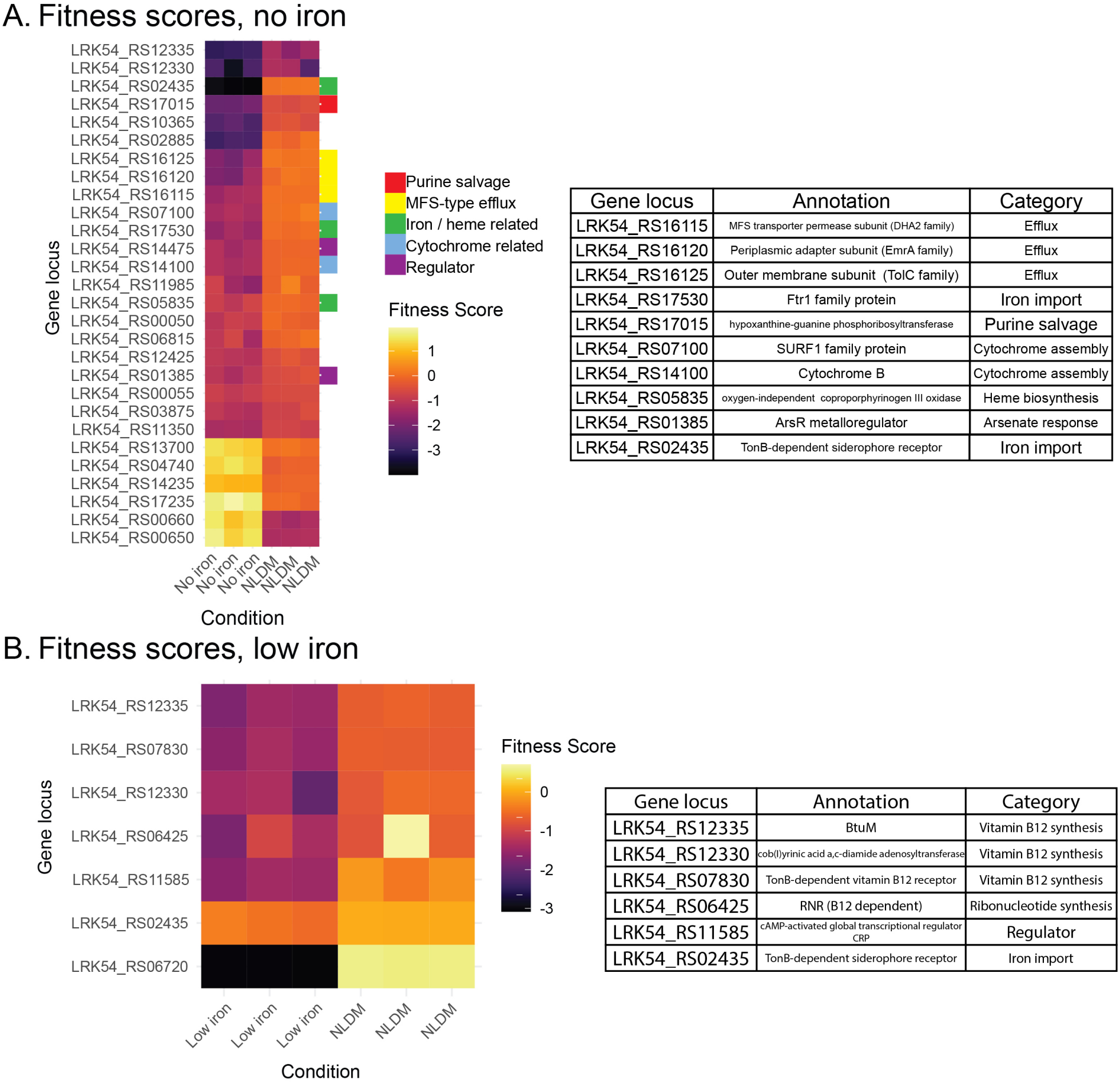
RB-TnSeq fitness scores in severely and moderately depleted iron. RB-TnSeq libraries in strain FW104-10B01 were cultured in NLDM under either severe (no iron added) or moderate (0.06 µM FeSO_4_) iron depletion. Replete concentrations of FeSO_4_ were used as a control. **(A)** Response to severe iron depletion elicits broad cellular remodeling, including cytochrome biosynthesis, purine salvaging, alongside strong fitness requirements for an MFS-type tripartite efflux pump (LRK54_RS16115-25), a Fur-regulated Ftr1-family transporter (LRK54_RS17530), a Fur-regulated TBDR (LRK54_RS02435), and an ArsR-family metalloregulator (LRK54_RS01385). **(B)** Moderate iron depletion triggers a metabolic shift in ribonucleotide synthesis pathways, from an iron-dependent pathway to a vitamin B12-dependent pathway. We also observe a mild fitness defect for the TBDR LRK54_RS02435 under moderate iron depletion. Full fitness scores are available in Table S11.

The MarR family of transcriptional regulators comprises well-characterized sensors for small aromatic carboxylates. In *E. coli*, the MarR regulator binding upstream of the *emrRAB* operon detects salicylate and controls the EmrAB-TolC multidrug efflux system. The closest homolog to the LRK54_RS16130 regulator characterized in PDB was 7L1I from *Acinetobacter baumannii*, which binds to indole-3-acetic acid (IAA), demonstrating an established affinity for tryptophan catabolites (Walton et al., 2022). Notably, some MarR family members also mediate Fur-independent iron starvation responses by monitoring intracellular aromatic metabolite flux. SlyA, a MarR family regulator in *Salmonella enterica*, responds to iron limitation by sensing elevated levels of aromatic carboxylates (Will & Fang, 2025). This regulatory logic provides a precedent for LRK54_RS16130, whose predicted ligand-binding cavity accommodates several anthranilate intermediates, linking intracellular catabolite accumulation to derepression of the adjacent efflux pump. We sought to further characterize the MarR family regulator by searching for potential binding motifs near the operon. Motif analysis identified a conserved palindromic operator motif positioned approximately 5 bp upstream of the first gene of the operon (Figure 10A, Table S12).

**Figure 10:**
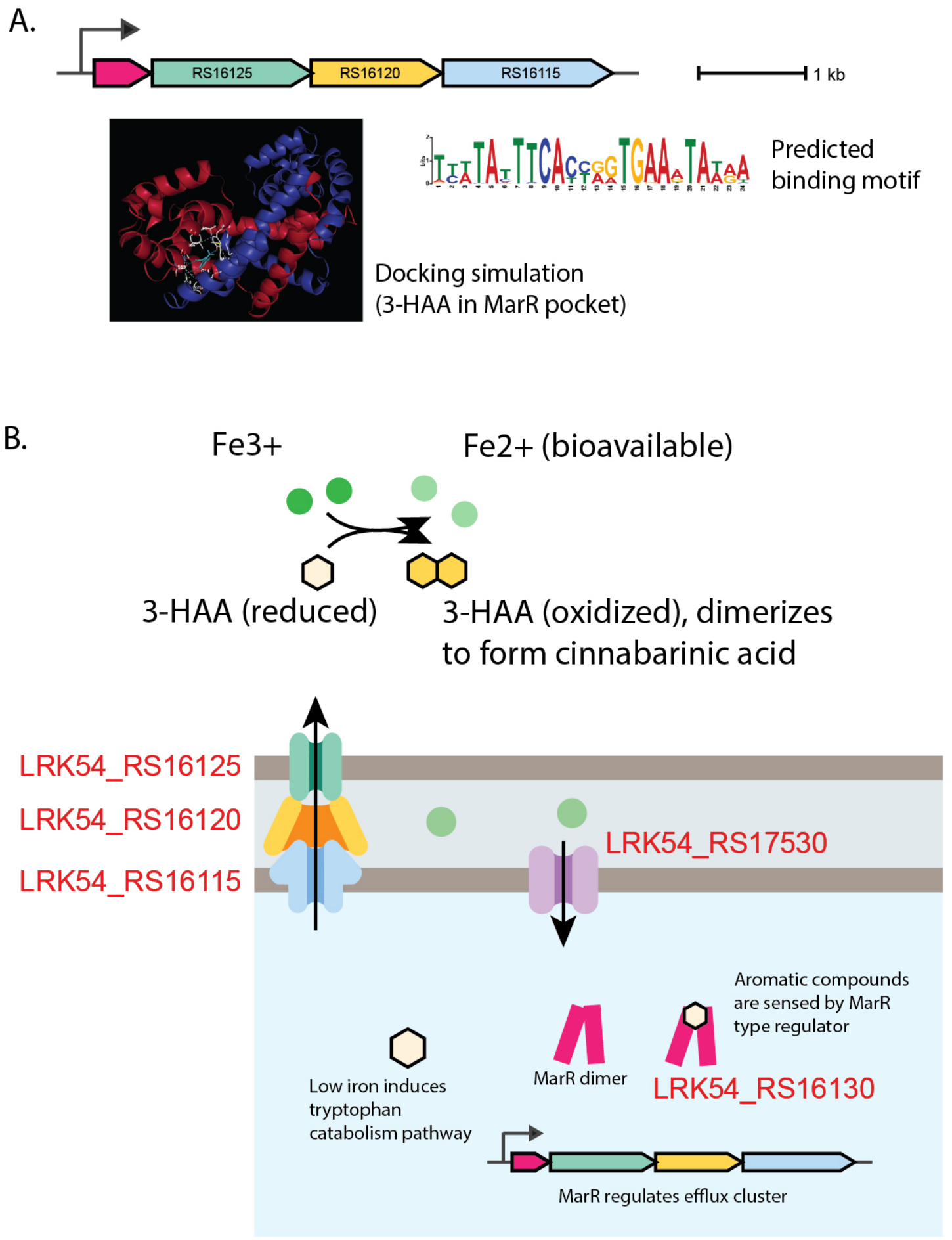
Proposed model for 3-HAA production and MarR-regulated efflux. **(A)** Computational predictions of the MarR regulator upstream of the tripartite efflux pump. AlphaFold3 predicted a high-confidence homodimer structure (ipTM = 0.90, pTM = 0.90), and blind docking with CB-Dock3 placed 3-HAA and related anthranilate intermediates within the inter-subunit effector-binding pocket with Vina scores of -5.4 to -6.9 kcal / mol (though binding energies in this range offer limited discrimination among small aromatic ligands and require experimental validation). Conserved palindromic operator motifs predicted upstream of the efflux operon are listed in Table S12, and structural/docking files are available in the SI data folder. **(B)** Proposed model for 3-HAA production, secretion, extracellular Fe^3+^ reduction, and Fe^2+^ uptake.

Under moderate depletion, we observed an early metabolic iron-sparing response alongside initial siderophore scavenging. Specifically, we identified strong fitness defects for a putative glycosyltransferase (LRK54_RS06720, the strongest single-gene phenotype under moderate depletion, though its specific role in cell-envelope or polysaccharide remodeling during iron restriction remains uncharacterized), and genes central for vitamin B12 scavenging (LRK54_RS12330-12335 and LRK54_RS07830), the cobalamin-dependent ribonucleotide reductase (RNR) gene (LRK54_RS06425), and a milder fitness defect for the Fur-regulated TBDR LRK54_RS02435 (Figure 9B).

Because of iron’s tendency to precipitate with oxyanions such as phosphate, and because phosphate was also extremely low in the groundwater geochemistry, we asked whether *Rhodanobacter* strains employed similar strategies to counteract phosphate depletion. We modified the traditional NLDM to use Wolfe’s Vitamin Mix, which doesn’t use phosphate, and titrated the phosphate concentrations down for an RB-TnSeq fitness assay. We saw key specific phenotypes for phosphate scavenging, including a phosphate-specific porin, and both the acid and alkaline phosphatases, but did not see evidence of overlap between low iron and low phosphate. Thus, while this has been observed in soil microbes, we found no fitness evidence that *Rhodanobacter* employs extracellular iron reduction as a response to low phosphate. Instead, the strong fitness scores in the phosphatases and lipid modifying genes imply that they prefer scavenging from organic phosphate.

## Discussion

### Annotation-based search for iron acquisition mechanisms in *Rhodanobacter*

Iron is a required co-factor in many common enzymes, and is a required micronutrient for almost all life, but exists in varying forms and concentrations in the environment. As a result, bacteria have evolved multiple strategies to acquire iron from their surroundings (Kümmerli, 2023). In this study, comparative genomics and Fur regulon reconstruction across 37 *Rhodanobacter* isolates revealed a streamlined iron-acquisition repertoire centered exclusively on ferrous iron import and xenosiderophore uptake (Figure 2B, Figure 3). Specifically, every genome encoded at least one ferrous iron uptake system: either the anaerobic FeoAB transporter (35/37 genomes), or cupredoxin-coupled FtrBC ferrous permease complexes (35/37 genomes; 22/23 lineages), while lacking canonical ferric iron ABC transporters and endogenous siderophore or phenazine BGCs (Figure 2B, Figure 3B, Figure S1).

Careful domain and gene neighborhood curation was critical to avoid misannotating heavy metal resistance loci as iron transporters. While Fur regulon reconstruction identified widespread Ftr1-family genes across *Rhodanobacter* (Figure 3A), closer inspection revealed that only the compact, cupredoxin-paired FtrBC systems represent true oxidation-coupled ferrous iron importers. By contrast, the larger Ftr1 paralogs containing C-terminal cytochrome c and ccb3-type oxidase domains co-transcribed with cation efflux pumps and PAP2 resembled the lead-resistance transporters PbtT and PbrT more closely, and are likely to be directly related to heavy metal resistance. Broadly, retaining these different loci under Fur control suggests that *Rhodanobacter* coordinates heavy metal detoxification with iron-starvation responses, which is likely an advantageous coupling at the ORR, where metal toxicity has been shown to exacerbate cellular iron demand (Goff et al., 2023). Similarly, Fur-dependent regulation of NnrS and 2-methylcitrate dehydratase (Figure 3A) illustrates how *Rhodanobacter* likely integrates nitrosative-stress defense and metabolic iron sparing directly into its primary iron starvation regulon.

To confirm that our bioinformatic pipeline did not overlook structurally atypical siderophores, we performed chrome azurol S (CAS) assays on filtered supernatants as well as on eight *Rhodanobacter* isolates (Figure S3). Consistent with our computational search, no iron chelation was detected across strains, ruling out non-canonical siderophore biosynthesis. Despite lacking endogenous chelators, *Rhodanobacter* maintains an extensive Fur-regulated arsenal of siderophore receptors (Figure 3A). Notably, in FW104-10B01, one TBDR (LRK54_RS04240) shares a divergent Fur-regulated promoter region and is strongly co-fit with the two-component regulatory system (LRK54_RS04235-30) homologous to the Xanthomonas gene *ColRS*, which has been shown to be required for growth under iron-limiting conditions (Subramoni et al., 2012). This suggests that *Rhodanobacter* can layer envelope-stress or metal-responsive two-component signaling onto Fur-mediated xenosiderophore piracy.

Broadly, it remains unclear why *Rhodanobacter* strains lack siderophores in their genomes, yet are able to acquire sufficient iron levels to dominate the ORR site. The presence of import genes but lack of biosynthesis implies that *Rhodanobacter* are potentially able to import foreign siderophores without having to produce their own. While we did not verify this interaction experimentally for these isolates, siderophore cheating between producers and non-producers is a documented phenomenon in soil and freshwater associated communities (Butaitė et al., 2017), and studies in *Rhodanobacter* have indicated that the genomes are small and under strong negative selection (Peng et al., 2022). However, our antiSMASH search yielded an average of 6.3 BGCs per genome, encoding arylpolyene pigments, acyl amino acids, and lassopeptides, collectively encompassing 4.5% of the genome on average. Thus, despite experiencing strong purifying selection, *Rhodanobacter* still maintains a typical bacterial allocation to secondary metabolism, comparable to the 3.7% global bacterial average (Cimermancic et al., 2014), suggesting that the absence of siderophore BGCs reflects a selective pressure against siderophore production rather than a broad loss of secondary-metabolite capacity. Alternatively, siderophore import may be inefficient or detrimental for the cell because of the high concentration of metal contaminants such as aluminum, which share affinity with siderophores and may be mistakenly imported by the cell. This has been observed in *Pseudomonas aeruginosa* (Cornelis, 2008), though this remains speculative.

### Characterization of a tryptophan-derived extracellular RAM

Growth characterization in different *Rhodanobacter* isolates revealed a wide range of iron demand thresholds. Specifically, we observed that FW104-MT42 was the most tolerant to iron depletion, whereas FW510-R12 was the least, with FW104-10B01 and FW510-T8 falling in between. However, FW510-R12 also had the highest final OD, and was the strongest producer of the RAM. Because well-level geochemical datasets rely on bulk ICP elemental measurements rather than sequential extractions, this variation cannot be mapped directly onto local iron speciation. Nevertheless, at their iron demand thresholds, all strains profiled exhibited the same yellow metabolite secretion phenotype, accompanied by signature absorption peaks at ∼350 nm and ∼420 nm.

Collectively, our chemical and genetic assays strongly suggest that by secreting a suite of kynurenine-pathway catabolites under low iron stress, *Rhodanobacter* strains are able to increase their survival under iron depletion by reducing ferric iron and some crystalline iron oxide particles from their surroundings. Within this reductant pool, 3-HAA is the most consistently enriched member across crude and fractionated samples, while the characteristic yellow pigmentation and dual-band UV-vis profile (∼350 nm and ∼420-450 nm) arise from the combined presence of 3-HAA, xanthurenic acid, and cinnabarinic acid. In particular, the ∼420-450 nm absorbance band and late-stage intensification of the yellow-orange phenotype are hallmark optical signatures of cinnabarinic acid and its subsequent aqueous oxidative transformation products (Gómez-Piñeiro et al., 2022).

To understand how ubiquitous this pathway was, we searched our 37 *Rhodanobacter* genome cohort for the genes involved in tryptophan metabolism and 3-HAA biosynthesis. Apart from kynurenine formamidase (*kynB*, COG1878 / EC 3.5.1.9), all genomes, including the reference strain *Rhodanobacter sp.* OK091, possessed the complete degradation pathway (Figure S4A). The presence of this pathway in a terrestrial ecotype indicates that the genomic capacity to synthesize 3-HAA is not restricted to the ORR, suggesting that any site-specific adaptation lies in the regulation and deployment of this reductant rather than gene content alone. Functional annotations for *kynB* were absent from both KEGG and SEED predictions in 26 out of the 37 genomes, including the FW510-R12 strain, which we demonstrated in this study to produce and secrete 3-HAA. Kynurenine formamidase is a cyclase-family metallohydrolase that catalyzes the conversion of N-formylkynurenine to kynurenine (Díaz-Sáez et al., 2014; Kurnasov et al., 2003). Synteny mapping against FW104-10B01 revealed that the *kynB* gene is on an accessory genomic island that is absent in FW510-R12 (Figure S4B). However, related *Xanthomonadales* strains with experimentally active kynurenine pathways also lacked COG1878 in KEGG (Lima et al., 2009), suggesting that N-formylkynurenine hydrolysis can occur by alternative mechanisms.

Specifically, this step could be catalyzed by a divergent cyclase-family enzyme, which has been shown to be promiscuous to multiple ligands, or alternatively, given the sterically accessible formamide group in N-formylkynurenine, by a moonlighting endogenous deformylase (Bjerregaard-Andersen et al., 2014; Dobrovolsky et al., 2005). Moreover, kynurenine formamidase is known to have evolved convergently from two unrelated folds, where metallo-hydrolases are bacteria-specific, while serine-triad ɑ/β-hydrolases occur in bacteria and eukaryotes (Ternes & Schönknecht, 2014). Searching the FW510-R12 genome for non-orthologous replacements identified a putative serine hydrolase, LRK53_RS07615, inserted 91 bp downstream of kynureninase (LRK53_RS07620), an insertion that was notably absent in all *kynB*-encoding strains (Figure S4B). Further work would be required to identify the specific gene that accomplishes this step in the *kynB*-deficient *Rhodanobacter* strains.

More broadly, the combination of false-positive transporter calls (Der and PbtT/PbrT-like paralogs) and false-negative pathway gaps (*kynB*) underscores the limitations of automated annotation alone when reconstructing secondary and trace-metal metabolism in non-model environmental taxa, highlighting the value of pairing comparative genomics with functional metabolomics and fitness screens.

### RB-TnSeq results in FW104-10B01 reveal additional insights into *Rhodanobacter* response to iron depletion

The RB-TnSeq results under moderately and severely low iron revealed several biological signatures. Under severely depleted iron, electron transport genes and purine salvage genes had strongly negative scores, as expected for a system-wide iron stress response. In addition, we identified a tripartite efflux system (LRK54_RS16125-16115) directly downstream of a MarR-family transcriptional regulator gene (LRK54_RS16130) as important under iron starvation. While drug efflux is a well-known role, emerging evidence indicates the physiological function of these pumps spans a wider range of non-drug transport duties (Pasqua et al., 2021). Structural modeling with AlphaFold3 and molecular docking with CB-dock3 (Abramson et al., 2024; Liu et al., 2026) suggest that, like its closely characterized homolog in *Acinetobacter baumannii*, the MarR homodimer contains a binding pocket capable of binding aromatic ligands, including 3-HAA and related anthranilate derivatives (Figure 10A). MarR regulators typically act as repressors that dissociate from their operator DNA regions upon binding an inducing ligand (Perera & Grove, 2010). Consistent with a repressor model, in which loss of the regulator constitutively derepresses the downstream efflux pump rather than impairing export, transposon insertions in LRK54_RS16130 itself showed neutral fitness across all tested iron regimes (-0.13 to -0.15 under moderate depletion; 0.09 to 0.11 under severe starvation; Table S11), in sharp contrast to the strongly deleterious phenotypes of insertions in the structural efflux subunits (LRK54_RS16115-25). Using MEME Suite tools, we identified a palindromic motif that represents a plausible binding target for MarR. Binding sites were found in all ORR Rhodanobacter isolates except FW106-HT46G03, where the candidate binding site had p-value=9.93E-5. Further experimental validation through an electrophoretic mobility shift assay (EMSA), or DAP-seq experiment, would be required to confirm physical DNA-protein binding and directly demonstrate 3-HAA mediated derepression of this operon.

In addition to the efflux complex, we also identified LRK54_RS17530 as critical under severe iron starvation (Figure 9A). Although our bioinformatic analysis grouped this gene with the PbtT/PbrT-like heavy metal resistance permeases due to its fused cytochrome c and cbb3 oxidase domains, along with its genomic proximity to a cation efflux pump and PAP2 phosphatase, its conserved Fur box and strong low-iron fitness defect demonstrate a direct functional role during iron deprivation. FW104-10B01 encodes redundant Fe^2+^ uptake systems (FeoAB and cupredoxin-coupled FtrBC) (Figure 3A), which could mask one another through functional redundancy in single knockout screens, whereas LRK54_RS17530 possesses a distinct fused cytochrome-oxidase architecture. This could suggest a specialized, non-overlapping function of this transporter under these particular iron restriction conditions, or a role in maintaining divalent cation balance when intracellular iron pools are exhausted (Figure 10B). Targeted biochemical and transport assays would determine the exact substrate specificity of LRK54_RS17530 and distinguish between direct Fe^2+^ uptake and broader divalent metal homeostasis.

The specific 3-HAA synthesis pathway genes we examined in targeted assays (HAO and TDO) did not appear in the fitness assay. We propose this is due to a “tragedy of the commons” phenomenon in well-mixed liquid cultures, where secreted products that benefit the whole community prevent a non-synthesizing mutant from being outcompeted. By contrast, loss of the LRK54_RS16125-16115 efflux pump remained strongly deleterious even in pooled competition because efflux is cell-autonomous, and mutants that continue synthesizing 3-HAA and related tryptophan catabolites under iron starvation but cannot export them suffer toxic intracellular accumulation. Fitness assays in droplets could directly identify these biosynthesis genes if desired.

We propose that intracellular accumulation of 3-HAA, along with its precursor molecules, drives active transcription of the tripartite efflux system and secretion into the extracellular environment (Figure 9B). This export serves a dual purpose: preventing intracellular toxicity from these accumulating aromatic compounds, and creating a local growth advantage by secreting the reductant required to mobilize mineral iron.

In moderately depleted iron, we observed a gene profile centered on metabolic iron sparing and initial xenosiderophore uptake, including iron-independent pathways for vitamin B12 import (LRK54_RS07830, LRK54_RS12330-12335), a class-2 ribonucleotide reductase (RNR; LRK54_RS06425), and the Fur-regulated TonB-dependent siderophore receptor LRK54_RS02435 (Figure 9B). Shifting from the iron-dependent class I RNR to the B12-dependent class II RNRs reduces baseline cellular iron demand during moderate restriction. Notably, while LRK54_RS02435 conferred a mild fitness advantage under moderate depletion, its fitness defect became substantially stronger under severe iron starvation alongside the induction of the MarR-regulated tripartite efflux system and LRK54_RS17530 (Figure 9A), demonstrating that *Rhodanobacter* intensifies xenosiderophore scavenging even as it deploys self-supplied reductive mobilization.

### Comparison to phenazines and siderophores

Consistent with our genomic analyses, which failed to identify phenazine BGCs, our metabolomic profiling also failed to detect phenazine core structures in the *Rhodanobacter* secretome. Phenazines represent a well-characterized class of antibiotic secondary metabolites that facilitate extracellular electron transfer under oxidant limitation and promote mineral iron acquisition via reductive mobilization (McRose et al., 2023; Y. Wang et al., 2010). Although 3-HAA and phenazines share redox-active properties, the mechanistic distinction between the two is critical. While phenazines are recyclable redox shuttles that undergo reversible redox cycling as they transfer electrons to the bacterial membrane, we expect 3-HAA to function as a sacrificial molecule that undergoes irreversible oxidative dimerization to form cinnabarinic acid, as evidenced by the distinct yellow phenotype observed under limited iron.

Our data suggest that in the absence of a specialized and recyclable redox shuttle, *Rhodanobacter* relies on a potentially sacrificial investment of its tryptophan metabolic pathway. Tryptophan is the most metabolically expensive amino acid for the cell to synthesize (Akashi & Gojobori, 2002), and deploying it as a consumable reductant imposes a substantial bioenergetic cost. This expected cost helps explain the tiered genetic response observed across iron limitation severities: under moderately low iron, *Rhodanobacter* conserves iron via B12-dependent metabolism and initiates low-cost xenosiderophore scavenging via LRK54_RS02435, whereas under severe restriction, it maximizes exogenous scavenging capacity while layering on kynurenine-pathway catabolism and efflux to directly reduce and mobilize mineral-bound iron when exogenous siderophores are insufficient.

Based on the established 3:1 molar reduction stoichiometry of 3-HAA (3 mol Fe^3+^ reduced per mole of 3-HAA at endpoint) (Nyhus et al., 1997), the 302-620 µM Fe^2+^ produced by low-iron supernatants within 30 minutes corresponds to an operational lower bound of ∼101-207 µM in 3-HAA-equivalent reducing capacity. Because tn::TDO and tn::HAO perturb flux across the broader kynurenine pathway, and because co-secreted intermediates such as xanthurenic acid and kynurenic acid are abundant in PPL SPE extracts and possess known metal-chelating and redox properties (Chobot et al., 2015), targeted LC-MS quantification and assays with purified individual pathway intermediates at physiologically inferred concentrations will be required to partition the exact reductive and chelating contributions of 3-HAA relative to its pathway partners. Even so, this magnitude confirms that *Rhodanobacter* invests substantially in extracellular reductant secretion under iron limitation.

Phenazine biosynthesis is largely a horizontally acquired trait (Dar et al., 2020), and the closest full biosynthetic operon is in *Dyella*. Lacking these horizontally acquired clusters, *Rhodanobacter* may have evolved reliance on tryptophan-derived RAMs as an alternative strategy for extracellular mineral iron mobilization. Notably, both 3-HAA and catecholate siderophores such as enterobactin originate from the central shikimate/chorismate pathway, but whereas enterobactin is assembled from isochorismate-derived 2,3-dihydroxybenzoate via an NRPS, 3-HAA is produced by routing chorismate through anthranilate into tryptophan biosynthesis and subsequent oxidative degradation (Figure 11).

**Figure 11:**
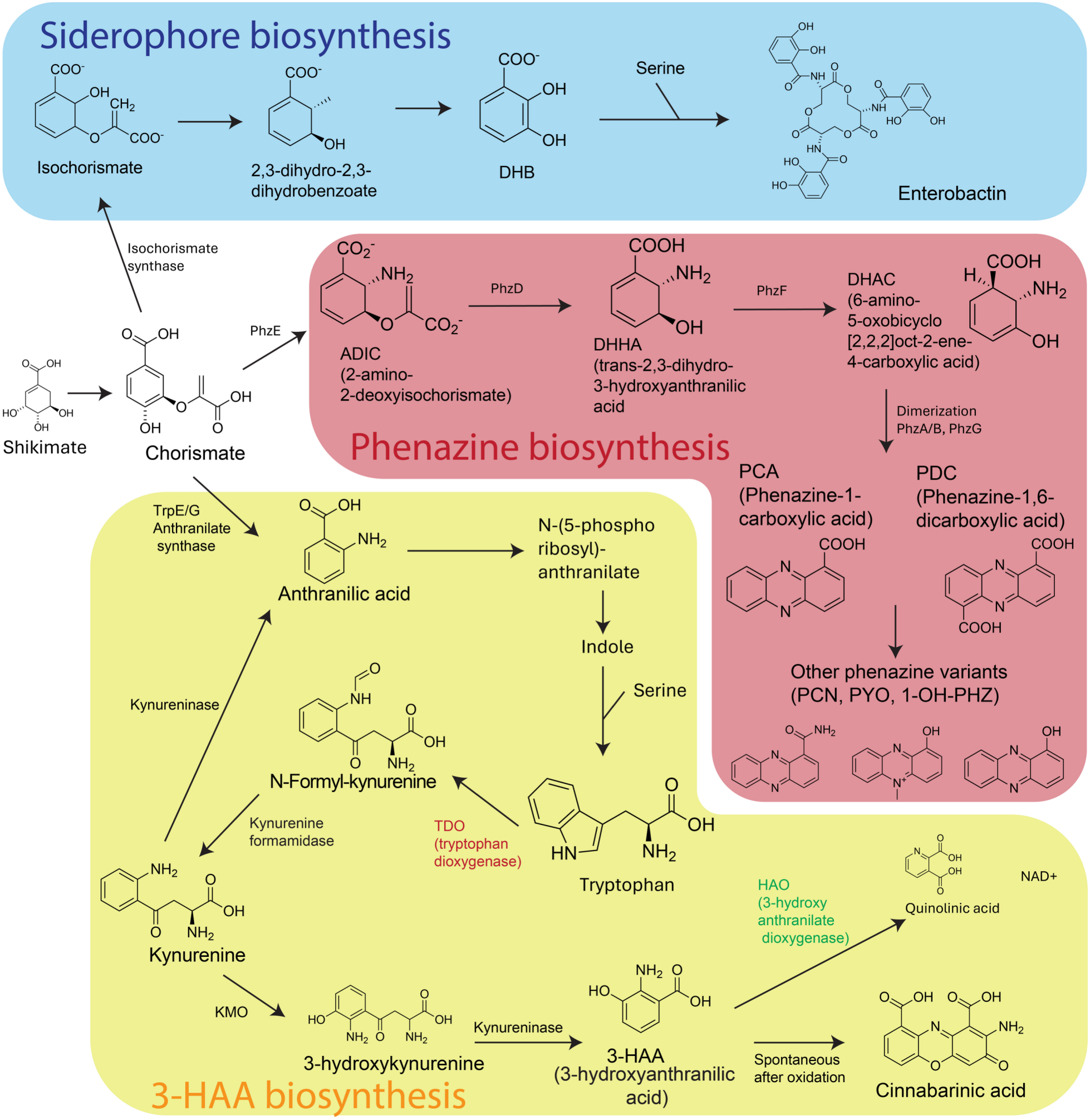
Comparison of biosynthetic pathways across Gram-negative bacteria. Phenazines, siderophores, and 3-HAA, three strategies employed by bacteria to facilitate iron acquisition. All three molecules feature large conjugated pi systems, and are structurally related to the chorismate parent molecule.

Finally, because redox shuttles frequently serve dual roles in alternative respiration, we investigated whether this pathway had a function in redox homeostasis, or if it functioned specifically as an iron-acquisition strategy. We cultured strains FW104-10B01 and FW510-R12 in a microaerobic environment under iron depletion, and aerated the resulting supernatants following growth, but did not observe any visual accumulation of pigment. This visual absence suggests that this pathway is not activated as a general electron sink strategy, though future metabolomics would be required to confirm this statement.

### 3-hydroxyanthranilate (3-HAA) in context

While anthranilate and tryptophan derivatives have well-documented redox properties and iron-chelation dynamics (Chobot et al., 2015), extracellular 3-HAA secretion has not previously been recognized as a prokaryotic trait. In fungal species, specifically *Cryptococcus neoformans* and *Saccharomyces cerevisiae*, 3-HAA serves as an extracellular reductant that converts ferric iron into bioavailable ferrous iron (Jacobson et al., 1998; Jung et al., 2008; Lesuisse et al., 1992; Nyhus et al., 1997), with pure 3-HAA exhibiting a maximal reducing capacity of 3 mol Fe^3+^ per mole of reductant. Notably, whereas unchelated fungal assays at pH 6.0 reported gradual reduction over several hours (t_1/2_ ≈ 3h), *Rhodanobacter* low-iron supernatants generated 302-620 µM of Fe^2+^ within 30 minutes, representing ∼101-207 µM in 3-HAA-equivalent reducing capacity, and mobilized up to ∼205 µM of Fe^2+^ from solid-phase ferrihydrite. Our observation of 3-HAA in *Rhodanobacter* isolates demonstrates that this mechanism is not restricted to fungi, but represents a broader, cross-kingdom strategy for extracellular iron mobilization.

Beyond its ecological implications, 3-HAA and hydroxykynurenine are of interest across host-microbiome and neurobiology research, primarily because of their ability to modulate neuroinflammation (Chobot et al., 2015). Although recent work highlights a role for gut bacterial tryptophan metabolism in host physiological signaling, the core evolutionary pressures driving these bacterial pathways are unclear. Our findings indicate that iron starvation serves as a driver for 3-HAA secretion in some bacteria, which may have implications more broadly across our understanding of host-microbe metabolic crosstalk.

### Ecology

Iron is an essential element that has an impact in shaping microbial communities. Furthermore, bacterial iron solubilization and toxic metal resistance are deeply intertwined (Daramola et al., 2026; Goff et al., 2023). Thus, studies about Rhodanobacter resistance to heavy metal toxicity are incomplete without an in-depth examination of their iron acquisition strategies. This study fills a knowledge gap by characterizing several *Rhodanobacter* isolates under iron depletion and adds to our picture of their iron acquisition capabilities.

The biogeography of *Rhodanobacter* has generally been difficult to pin down. Based on 16S metagenomics, *Rhodanobacter* species have been reported to account for up to 80% of the community, but closer examination of the underlying data shows that there is high variation, both well-to-well and temporally.

The lack of endogenous siderophore synthesis pathways in *Rhodanobacter* raises fundamental questions about how they are able to maintain dominance in low-iron subsurface environments. High-affinity siderophores represent a high metabolic cost investment, and are vulnerable to exploitation by public goods “cheaters”, or to rapid wash-out in dynamic hydrologic settings (Kramer et al., 2020; Lerch et al., 2022). Recent studies in *E. coli* reveal that under these rapid renewal conditions, where siderophores become too dilute to capture ferric iron, they instead rely on ferrous iron-amino acid complexes (Lara-Gutiérrez et al., 2026).

Furthermore, although NLDM contains abundant amino acids capable of weak ferrous-iron complexation, background amino-acid chelation alone cannot explain our physiological results, because the tn::TDO mutant exhibits a severe growth defect in complete NLDM that is specifically rescued by the wild-type supernatant (Figure 8C). Rather than acting as a passive background ligand, 3-HAA provides active reducing power that is required to mobilize ferric iron into the bioavailable ferrous pool.

Ultimately, our findings resolve a central ecological paradox of subsurface iron acquisition: how a genus that lacks endogenous siderophore biosynthesis and cannot rely solely on xenosiderophore piracy when it dominates low-diversity groundwater communities, persists in oxidized, iron-limited environments. Because hydraulic washout in flowing groundwater and exploitation by non-producing cheaters penalize costly public-good chelators, *Rhodanobacter* instead repurposes a widely conserved intermediate of tryptophan catabolism, 3-HAA, as an exported, likely consumable reductant that dissolves poorly crystalline ferric minerals into the ferrous iron targeted by its FeoAB and FtrBC transporters. By coupling this low-cost, cell-autonomous reductive strategy with Fur-regulated TBDRs, *Rhodanobacter* maintains iron homeostasis across shifting plume conditions without carrying the biosynthetic burden of siderophore production.

## Methods

### Calculations of bioavailable iron at the ORR

All calculations for the extractable, bioavailable, reducible, and oxidizable iron fractions were based on measurements from a previous sequential extraction study, which sampled roughly every 20 centimeters below ground and measured extractable, exchangeable, reducible, and oxidizable iron fractions (Thorgersen et al., 2023). Total iron values were obtained by microwaving the sediment in nitric acid. Because the sampled depths weren’t exactly the same between the background well EB271 and contaminated well EB106, we took the average of these to obtain overall fractions of non-extractable, oxidizable, reducible, and bioavailable iron. Results were visualized using ggplot in R, and specific percentages are available in Table S1.

### Bioinformatics

#### Core-marker phylogenetic reconstruction

Coding sequences of 12 single-copy bacterial housekeeping genes (*rpoB, rpoC, gyrB, gyrA, recA, dnaK, atpD, pyrG, lepA, groL, rpoD, and nusA*) from *Rhodanobacter denitrificans* DSM-24678 were queried against all 37 *Rhodanobacter* genome assemblies using blastn (E<1E-20). Top full-length hits for each marker were globally aligned to the reference coding sequence using Biostrings, trimmed to remove columns containing >10% gaps or ambiguous bases, and concatenated into a 26,247 bp nucleotide supermatrix. Starting from a JC69 BioNJ distance tree, a maximum-likelihood phylogeny was inferred in R using phangorn v2, under a general time-reversible substitution model with four distinct gamma rate categories and invariant sites (GTR+G4+I) and nearest-neighbor interchange (NNI) topology rearrangement, then midpoint rooted and visualized with ggtree in R.

#### Annotation and antiSMASH searches

38 *Rhodanobacter* genomes, 37 isolated from the ORR and one unrelated, were downloaded from their NCBI accessions (see Table S2). The DOE KBase platform was used to curate and query the genomes for annotations (Wood-Charlson et al., 2026). To ensure that high-quality genomes were used, we gated based on SCG completeness > 95%, SCG redundancy <5%, N50 > 50 kb, coding density 700-1,100 genes/Mb, and assembly length 3.0-5.0 Mb. With the exception of OR444, all genomes passed these metrics. The 37 high-quality genomes were then passed through our annotation pipelines.

To account for clonal redundancy among isolates from the same well (notably the FW106-PBR series), we additionally grouped the 37 quality-filtered assemblies via single-linkage clustering at a >0.9 Jaccard similarity cutoff, yielding 23 independent lineages (7 multi-strain clusters and 16 singletons) used to compute our dereplicated prevalence denominators (Table S2).

To assess for iron acquisition mechanisms, we employed a multilayered search approach. Protein domains and KEGG orthologs were identified using HMMER v3.4 (hmmer.org) via pyhmmer v0.12.3 (Larralde & Zeller, 2023) against Pfam-A, NCBIfam (including TIGRFAM), and KOfam. Profile matches were filtered using model-specific curated gathering thresholds for Pfam-A and NCBIfam, and profile-specific score cutoffs (ko_list) for KOfam. KOfam profiles lacking curated thresholds were excluded. Biosynthetic gene clusters were predicted with antiSMASH 8.0.4, and run on the GenBank-formatted records with gene finding disabled. Results were summarized in a presence/absence dataframe and visualized with ggplot in R.

#### Fur regulon reconstruction

To identify Fur-regulated genes, we searched for candidate Fur binding sites in upstream regions of available Rhodanobacter genomes and selected the genes that have evolutionarily conserved Fur sites.

First, we calculated a *Rhodanobacter*-specific Fur motif. For the search of the motif, we downloaded 150 Rhodanobacter genomes from NCBI and dereplicated the genome set using dRep (Olm et al., 2017) to remove nearly identical genome assemblies. Orthologous groups in this genome set were calculated with Orthofinder v2.5.5 (Emms & Kelly, 2019). In the dereplicated set of 98 genomes, we searched for candidate Fur binding sites using FIMO (Grant et al., 2011). For the initial search, we used a letter-probability matrix calculated from Fur binding sites of *Xanthomonadales*. The set of *Xanthomonadales* Fur sites was downloaded from the RegPrecise database (Novichkov et al., 2013). From the results of the initial search, we selected five orthologous groups with the highest number of predicted Fur sites, collected gene upstream regions and searched for the Rhodanobacter-specific Fur motif in these sequences. MEME v5.5.5 (Bailey & Elkan, 1994) was used for this search with the -minw 18 -maxw 21 -pal parameters.

Second, we used the identified *Rhodanobacter*-specific Fur motif for comparative genomic reconstruction of Fur regulons. We searched for candidate Fur sites in upstream sequences of the set of 98 Rhodanobacter genomes with FIMO, using a p-value cutoff of 1E-5 (Grant et al., 2011). Orthologous groups of genes with at least 5 candidate binding sites were considered evolutionarily conserved Fur targets. If one binding site was predicted upstream of two genes transcribed in opposite directions, we selected the gene with a higher number of regulated orthologs. For the list of orthologous groups with conserved Fur sites, we selected genes from 37 quality-filtered *Rhodanobacter* isolates (36 isolated at ORR), examined the gene neighborhoods, and categorized polycistronic and monocistronic gene clusters. Full lists of predicted sites and conserved loci are available in Tables S3-S4.

#### MarR motif identification

To identify a putative motif for the MarR family regulator, we collected upstream regions of LRK54_RS16130 orthologs and searched for a conserved sequence motif using MEME v5.5.5. The most significant motif was used to identify candidate LRK54_RS16130 binding sites with FIMO in upstream sequences of Rhodanobacter genes, using a p-value cutoff of 1E-5.

#### Kynurenine pathway annotations

We relied on KEGG and SEED annotations to generate our presence/absence analysis for the 3-HAA biosynthesis pathway. These were computed with RAPSearch2 and required a minimum coverage of 80% and minimum identity of 30%. For the assemblies that lacked coding sequence predictions, we predicted open reading frames (ORFs) de novo using pyrodigal v3.7.1, based on Prodigal. Our search included three sets of genes. First, we searched for the core set of 3-HAA biosynthesis enzymes: tryptophan 2,3-dioxygenase (EC 1.13.11.11), kynurenine formamidase (EC 3.5.1.9), kynurenine 3-monooxygenase (EC 1.14.13.9), and kynureninase (KynU, EC 3.7.1.3). Second, we searched for downstream and branch enzymes, including 3-hydroxyanthranilate 3,4-dioxygenase (EC 1.13.11.6), 2-amino-3-carboxymuconate-6-semialdehyde decarboxylase (EC 4.1.1.45), and FAD-dependent anthranilate 3-monooxygenase (EC 1.14.14.8). Third, we searched for alternative tryptophan biosynthesis pathways via anthranilate synthase (EC 4.1.3.27). For each EC-mapped enzyme, we retrieved 20 curated reference protein sequences via the KEGG REST API, prioritizing Rhodanobacter, Xanthomonadales, and model bacteria. We then used tblastn (NCBI BLAST+ v2.15.0) to query against all 37 assemblies, with an E-value=1E-5 cutoff.

Finally, we searched for possible KynB substitutes in the 26 KynB-absent genomes, based on the rationale described in the discussion. Because formamidase enzymes are canonically substrate-promiscuous, we relaxed our similarity cutoffs during this candidate discovery search. First, we ruled out known serine and eukaryotic formamidases that accomplish this step in eukaryotes by scanning predicted proteomes with Pfam HMMs PF00561.27 and PF02244.23 at curated gathering cutoffs (>25.8 and >22.1 bits, plus E-value < 1E-3 for PF02244), and cross-checking hits with BLASTP against KEGG EC 3.5.1.9 (K01432 and K14263, >35% identity and E-value < 1E-15). We also searched for known monooxygenase bypasses by searching for EC 1.14.* (>40% identity, >70% query coverage, and E-value < 1E-20). Second, based on existing literature about another recently discovered KynB substitute in Xanthomonas, XAC2393, we also performed an ortholog search using tblastn for XAC2393 in the *Rhodanobacter* genomes, with a cutoff of 1E-5. Third, we searched for additional substitute hydrolases and deformylases in FW510-R12 and FW510-T8, two strains that were experimentally characterized in this study but lacked a KEGG annotation for EC3.5.1.9, for potential alternatives in their predicted protein sequences. We specifically examined three types of genes: (1) hydrolases within two genes of another core kynurenine pathway gene, (2) proteins contained an arylformamidase fold (PF07859.21; K01432) in both KEGG (E-value < 1E-3) and Pfam (>25 bits), and finally, (3) genes with non-mobile C-N amide, amidohydrolase, and isochorismatase-fold hydrolases that were absent from the KynB-present genomes and relatively well-conserved in KynB-absent genomes (>12/26 at >70% identity). We inspected all candidates manually for their synteny and screened across all 37 assemblies via tblastn (E-value <1E-5) for presence/absence distribution among KynB present vs. KynB absent strains, calling intact orthologs at 70% identity, 70% query coverage, and E-value < 1E-20 (Figure S4).

### Media preparation and culture growth

Isolates were initially revived from glycerol stocks by plating onto R2A agar (Sigma) at 30°C. Overnight cultures in 5 mL culture tubes (Falcon) were inoculated from a single colony into R2A (HiMedia), a rich low-nutrient media designed for growth of bacteria from water samples, and incubated at 30°C with 200 rpm shaking. All iron and phosphate depletion assays were conducted in a modified NLDM, using Wolfe’s Vitamin mix (Wolin et al., 1963) to control for the presence of phosphate instead of the ATCC vitamin mix that is typically used (De Raad et al., 2022). Genuine iron and phosphate elimination is difficult to achieve due to residual contaminants in glassware; to mitigate this, we used plastic tubes and flasks where possible, and for autoclaved media, glass bottles were rinsed in milli-Q water and autoclaved 4 times. Because we did not require a completely depleted media for our iron-limitation experiments, and wanted to avoid unintended perturbations, such as non-specific removal of other essential divalent cations and altered metal-ion speciation, we did not pursue Chelex treatment, though this is often used to ensure complete iron removal from growth media (Nabatilan et al., 2024; Richardson et al., 2018). Falcon 96-well microtitre plates were used for growth assays, and 5 mL Falcon culture tubes were used for sample collection in the case of RB-TnSeq processing.

For strains used in this study, see Table S13.

### Growth curves and EC50 calculations

Overnight cultures were grown to saturation in R2A media (HiMedia) at 30°C under 200 rpm shaking conditions. Cultures were then pelleted at 6,000 rcf for 10 minutes at RT, washed 3x in iron-free NLDM by repeatedly resuspending in 1x culture volume and centrifuging, and then inoculated to an initial OD_600_ of 0.02 in 200 µL volumes in a 96-well Falcon plate. Initial OD measurements of the overnight cultures were performed in a Shimadzu UV-1280 cuvette reader using 1 cm cuvettes, and growth curve measurements were performed in a Synergy H1 plate reader. Plate reader measurements were always taken as a pathway-corrected OD_600_, with subtracted blank values. Graphing was performed using ggplot2 in R. Logistic fitting was performed in R using the SSLogis package to fit the average ODs at each FeSO4 concentration to a 4-parameter logistic curve. For raw data and the processing scripts used to generate the figures, see the SI data package.

### Characterization and validation of indexed mutants

The FW104-10B01 RB-TnSeq library used in this study was previously generated by Carlson et al. 2019, and included a genome-wide collection of indexed transposon insertion mutants. To characterize the importance of 3-HAA in iron acquisition, we picked a mutant for TDO, an upstream enzyme, and HAO, a downstream enzyme, in its biosynthetic pathway. To verify the mutants, we amplified the barcode using oAD895/oAD1021 (Table S13) and checked the barcode obtained from Sanger sequencing against the previously mapped barcodes. We grew the wildtype, tn::TDO, and tn::HAO strains in triplicate, using the same methods described previously.

We validated these growth effects in two ways: first, we selected a second, independent indexed transposon mutant for each target gene from the collection and verified that the fitness phenotypes were reproducible. Second, we chemically rescued the tn::TDO growth defect by mixing filtered supernatant from the wild-type FW104-10B01 strain grown under low-iron conditions in a 1:1 ratio with 2x low-iron NLDM (yielding a final 1x NLDM base), compared against 2x low-iron NLDM mixed 1:1 with milliQ water. Strain information, including transposon insertion details, is included in Table S13.

### RB-TnSeq and targeted genetic assays

To identify genes important for fitness under moderate and severe iron depletion, we performed fitness screens using a previously generated genome-wide randomly barcoded RB-TnSeq library in FW104-10B01 (Chen et al., 2024). Briefly, libraries were grown in R2A with 5 µg/mL kanamycin to stationary phase, followed by 3 washes in NLDM without iron or phosphate supplementation and inoculation to OD_600_ = 0.02 in NLDM with modified iron concentrations using methods described above under growth curves section. Libraries were grown to mid-log, centrifuged for 10 minutes at 10,000 rcf, and harvested using the Qiagen DNeasy blood & tissue kit. We performed DNA barcode sequencing and calculated fitness scores using pipelines described previously (Wetmore et al., 2015). Data for this is available in the fitness browser at https://fit.genomics.lbl.gov/.

To specifically evaluate the role of 3-HAA biosynthesis, we examined individual transposon mutants from a previously arrayed collection of the RB-TnSeq library (Carlson et al., 2019). Prior to use, we validated the insertion sites of these mutants by using primers oAD895 and oAD1021 to amplify the U1/U2 containing region and Sanger sequencing to confirm the barcode (Table S13).

### Ferrozine assay to quantify iron reduction

Iron reduction activity was measured using a colorimetric ferrozine assay, based on previously established protocols (Braunschweig et al., 2012).

First, the ferrozine reagent was prepared by first creating a 1 g/L aqueous solution of FerroZine iron reagent (Thermo Scientific), and then dissolving ammonium acetate (Sigma) into this ferrozine solution at 500 g/L. The ferrozine reagent was kept at 4 °C in the dark, and a standard curve was generated for every assay to ensure maintained sensitivity of this reagent.

Second, ferric and ferrous iron stock solutions were prepared. FeCl_3_ was diluted in 0.1 N HCl to a final concentration of 10 mM, and FeCl_2_ was diluted in 0.5 N HCl to a final concentration of 20 mM. To create solutions for the standard curve, 1 mL dilutions were prepared of 2, 1, 0.5, 0.2, and 0 mM FeCl_2_ in 0.5 N HCl. Standards were prepared fresh every time, and stock solutions were always used within a week of preparation, since the iron was observed to precipitate out of solution relatively quickly.

Finally, positive and negative controls were prepared. We created a 10 mM stock solution of ascorbic acid in 50 mM PIPES (pH=7) and used freshly diluted solutions of 1 mM and 100 µM as positive controls for our assay. We also used several negative controls: FeCl_3_ incubated with PIPES buffer, along with PIPES alone, and growth media incubated with FeCl_3_.

To run our assay, all samples, including positive and negative controls, were incubated with the FeCl_3_ solution at a 1:1 volume ratio for 30 minutes in the dark, followed by an immediate 1:10 dilution into 1 N HCl to stop the reaction. Following incubation, we added 100 µL of this reaction to 100 µL of the ferrozine reagent in a 96-well microtitre plate (Falcon) and incubated this mix for 5 minutes in the dark at room temperature. Final absorbances were read at 562 nm in a Synergy H1 plate reader.

To calculate the standard curves, we first visualized the absorbances using ggplot2 in R to verify that the working range was linear (Figure S2). Then, we used the ordinary least squares (OLS) regression function in R to generate a linear function mapping ferrous iron concentration to OD562. Finally, Fe^2+^ concentrations were back calculated according to the derived functions. Raw data is available in the data_summary package.

### Iron-coated particles

Silica particles were coated with ferrihydrite or hematite following previously described protocols (Schwertmann & Cornell, 2000), with modifications. Acid-washed quartz sand (250 g, -50/ +70 mesh, 177-297 µm; Sigma-Aldrich) was combined with 50 mL of 0.01 M NaNO_3_ (adjusted to pH 5.0 using 0.1 M HNO_3_) and 200 mL of Milli-Q water in a high-density polyethylene vessel. The slurry was agitated on an orbital shaker for 24 h. Subsequently, 10.0 g of mineral powder (ferrihydrite or hematite) pulverized and sieved through 106 µm mesh) was added, and the mixture was shaken for an additional 24 h. The coated slurry was transferred to an evaporation vessel and dried overnight at 100 °C. The dried media was washed with deionized water until the supernatant became optically clear and the effluent electrical conductivity matched background deionized water. The purified coated sand was dried at 100 °C overnight and stored desiccated prior to use. For downstream ferrozine assays, uncoated, ferrihydrite-coated, and hematite-coated particles were incubated with either supernatant or PIPES buffer for 12 hours, after which supernatant aliquots were diluted 1:10 directly into 1 N HCl (without exogenous FeCl_3_ addition) and reacted with ferrozine reagent as described above.

### UV-visible spectrophotometry

UV-visible spectrophotometry was performed on filtered supernatants using the Shimadzu UV-1280 cuvette reader, using the instrument’s base correction to generate control-blanked curves. A full table of absorbance values is available in the supplementary data. Data were then plotted for visual analysis using ggplot in R.

### CAS assay to screen for siderophore production in *Rhodanobacter* isolates

Siderophore production was assessed using the CAS overlay method based on previously described protocols (S. Wang et al., 2021).

3 solutions were prepared: (1) HDTMA (hexadecyltrimethylammonium bromide) solution was prepared by adding 0.0365 g to 20 mL milliQ H2O and placing the solution at 37 °C while stirring to promote solubilization. (2) 1 mM FeCl3·6H2O solution was prepared using 10 mM HCl as the solvent. (3) CAS solution was prepared by adding 0.0302 g of CAS (Sigma) to 25 mL of ddH2O while gently stirring with a sterile magnetic stir bar.

The solutions were then sequentially combined under gentle stirring to avoid precipitate, which was observed when reagents were combined too quickly. 5 mL of the 1 mM FeCl3·6H2O (in 10 mM HCl) was added to the 25 mL of CAS solution while gently stirring (the solution turns into dark reddish black color). Then, 20 mL of the HDTMA solution was gently added while stirring (this yields a dark blue solution).

Finally, a 400 mL solution of 100 mM PIPES buffer (adjusted to pH 6.8) with 5 g of agarose was created. The agarose + PIPES buffer mixture and the CAS-Fe solution were autoclaved separately at 121 °C for 15 min. The entirety of the CAS-Fe solution was carefully added to the entirety of the PIPES Buffer in a biosafety cabinet. This mixed solution was kept at 50 °C until it was used for the overlay assay within 24 hours. Longer term storage of the solutions was found to lead to precipitation, and trace metal adsorption from its glass storage container, both of which affected the assay results.

To perform the overlays, overnight cultures of the strains of interest were washed three times in PBS, and 50 μL colonies were spotted onto plates containing NLDM without iron. Colonies were allowed to grow 24 hours. Finally, 1 mm layers of the CAS shuttle agarose solution were poured on each plate and allowed to develop in the dark for 8 hours.

### Metabolomics analyses

#### Sample collection

*Rhodanobacter denitrificans* strain FW104-10B01 and *Rhodanobacter thiooxydans* strain FW510-R12 were grown in 15 mL NLDM with replete (3.6 µM) or low (0.1125 µM) concentrations of FeSO_4_ until early stationary phase, when there was visible accumulation of the yellow metabolite in the low-iron supernatants. Cultures were centrifuged at 3,000 rcf for 10 minutes at 10 °C (5430R, Eppendorf) and filtered through 0.22 µm PVDF filters (UFC30GVNB, Millipore). Filtrates collected for preparative HPLC, SPE and LC-MS/MS were frozen at -80°C.

#### Unfractionated samples

4 mL of frozen supernatant was lyophilized (7670520, Labconco) for two days until dry and then processed for LC-MS/MS following the procedures below.

#### Fractionation with PrepHPLC

15 mL of frozen supernatant was lyophilized and resuspended in 1.5 mL LC-MS grade Water (9831-03, JT Baker), re-filtered through 0.22 µm PVDF filters (UFC30GVNB, Millipore), and transferred to clear glass vials (46610-724A, VWR) sealed with screw caps (5185−5820, Agilent). 450 µL of each sample was fractionated using an Agilent 1260 HPLC with a ZORBAX Eclipse XDB C18 column (970150-902, Agilent); LC parameters are available in Table S7. 1.5 mL fractions with visible yellow compound (#9 and #10 out of 22, 4 and 4.5 minutes respectively) were collected in glass culture tubes (47729-576, VWR) and transferred to 2 mL Eppendorf tubes (022363352, Eppendorf). All fractions were dried by vacuum concentration (SpeedVac Concentrator, Thermo) and then stored at -80°C until LC-MS/MS analysis following the same procedures below.

#### Fractionation with PPL SPE

2 mL of FW510-R12 supernatant was fractionated using a Bond Elut Mega - PPL 500 mg 6 mL (Agilent PN12255001) cartridge. The column was conditioned with 3 column volumes of LC-MS grade methanol and equilibrated with 5 column volumes of LC-MS grade water. The sample was applied to the column (we confirmed it did not flow through by visible evaluation of the bed color and eluate), then 2 column volumes of water were applied (again verifying by visible evaluation that the yellow component remained on the column), and eluted in 20% v/v LC-MS grade acetonitrile in water, and eluate was collected until visibly no additional yellow color was eluted. The yellow eluate was dried by vacuum concentration (the dried material had a dark orange color to it) and stored at -80°C until LC-MS/MS analysis following the same procedures below.

#### LC-MS/MS

Dried extracts were resuspended in 200 µL LC-MS methanol (MX0486-1, Sigma-Aldrich), vortexed, and centrifuged (5430R, Eppendorf) at 10,000 rcf for 5 min at 10 °C. Supernatants were filtered through 0.22 µm PVDF membranes (UFC30GVNB, Millipore), then filtrates were transferred to amber glass vials with inserts (5188−6592, Agilent), and sealed with screw caps (5185−5820, Agilent). The samples were analyzed using an LC-MS/MS system consisting of an Agilent 1290 Infinity UHPLC and a Thermo Q Exactive Orbitrap, and analyzed according to established methods for non-polar (C18) (B. Louie et al., 2024a) and polar (HILIC) (B. Louie et al., 2024b) metabolites in positive and negative modes. See SI table S7 for the detailed LC and mass spectrometry conditions.

#### Data Analysis

Raw data were converted to mzML format (ThermoRawFileParser version 1.4.2, Hulstaert et al., 2020) and processed for feature detection using the Everything Bagel pipeline (Shin et al., 2026). The extracted features were filtered to retain features with retention times between 0.8 and 10.5 minutes. Background signal was removed by filtering for features exceeding the extraction control blank by at least 100,000. For multi-ion feature groups, the most intense peak was selected as the representative ion (removing additional isotopes, adducts, in source fragments associated with the main peak).

Downstream processing was conducted using Feature-Based Molecular Networking (FBMN) in GNPS2 (Nothias et al., 2020). Feature-associated MS/MS spectra were matched against reference spectra. Annotated features included those with high-quality library matches (matching polarity, a mass error within 10 ppm and a MQScore above 0.85) or when a feature had an m/z and retention time value matching those from our in-house standards of pathway metabolites. Annotations were considered identified compounds when validated with both spectral matching and retention time similarity to standard whereas annotations were considered putative when validated on either spectral matching or retention time similarity to standard but not both. Enrichment scores were calculated as the log fold change of the peak area in low vs. replete iron conditions, adjusted with a pseudocount to account for zero area peaks:

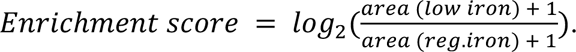

Finally, we used Claude Code to implement a series of search steps to identify tryptophan metabolites, yellow pigments, and redox-active compounds. First, the compound names were cleaned and formatted to obtain queryable chemical names. Second, curated Regex matching was performed directly on the annotations to flag known redox-active and yellow chemical classes, including ommochromes (xanthommatin), kynurenine metabolites, flavins, quinones, and coumarins. We queried the uncurated compounds with the PubChem API, flagging compounds with “yellow” described in the physical property records, or with dual-band UV-Vis signatures characteristic of redox-active chromophores: one near 360 ± 20 nm and one near 450 ± 20 nm. We also parsed the PubChem records to distinguish experimental data from computed predictions, assigning “yes” to experimentally verified descriptions and “probable” to predicted or unverified descriptions. Finally, tryptophan metabolites were flagged across all branches of the KEGG map00380 pathway. All tagged compounds were manually verified by the authors.

For visualization, ggraph was used to plot the network, excluding singleton matches, and ggplot2 was used to plot the top 20 enriched compounds. Filtering scripts and processed tables are available in the supplementary information.

## Data availability

All supplementary tables are available as a separate Excel file in the supplementary material.

Supplementary files, including analysis and visualization scripts, are deposited under the DOI: 10.5281/zenodo.25254441.

LC-MS/MS output and raw data are available under the DOI:10.25345/C5VH5D01S.

RB-TnSeq data is available for download and visualization at https://fit.genomics.lbl.gov/cgi-bin/org.cgi?orgId=rhodanobacter_10B01.

## Acknowledgements

We thank Mingfei Chen (LBNL) for assistance with the ferrozine assay, and for providing and testing iron-coated silica particles. We thank Adam M. Deutschbauer (LBNL) for providing the FW104-10B01 RB-TnSeq library and Morgan T. Price for downstream fitness analysis. We also thank Shekhar Mishra, Jennifer Kuehl, and Jennifer Goff for helpful discussions and their domain-specific expertise. We thank Lucy Zeng (LBNL) and Peter Walian (LBNL) for images of the iron-oxide coating process. We thank Markus de Raad (LBNL) for assistance with NLDM. This work was conducted with funding from ENIGMA (Ecosystems and Networks Integrated with Genes and Molecular Assemblies (https://enigma.lbl.gov/)), a Scientific Focus Area led by Lawrence Berkeley National Laboratory, is based upon work supported by the U.S. Department of Energy, Office of Science, Office of Biological & Environmental Research under contract number DE-AC02-05CH11231, and was partially supported by the NSF graduate research fellowship program (DGE 2146752). Claude Code (Anthropic) was used to generate some analysis and visualization scripts in R; all code and output were reviewed, refined, and validated by the authors, and the generated scripts are available in the SI data package.

## Author contributions

A.H. and A.P.A. conceptualized the project. A.H., A.K., and S.M.K. performed computational analysis. A.H., A.K., A.P.A., S.M.K., and C.M.H. wrote the paper. A.H. and C.M.H. performed experiments. All authors reviewed and approved the final manuscript.

## Supplementary figures

**Figure S1:**
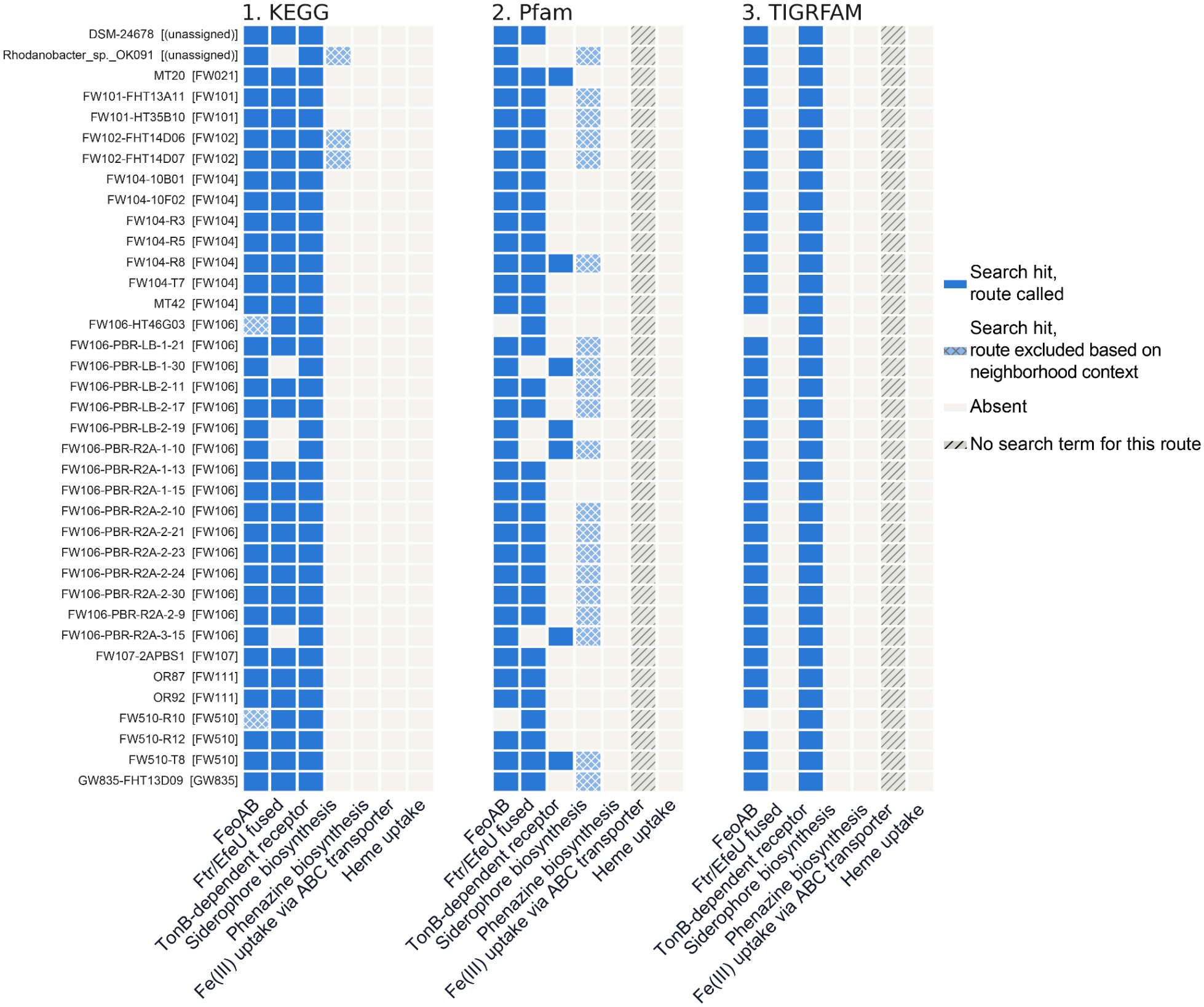
Summary of annotation search layer, which broadly revealed universal mechanisms for ferrous uptake and was negative for independent ferric iron acquisition. Excluded genes are explained in the results section. Specific gene loci from these search layers are available in the SI data folder.

**Figure S2:**
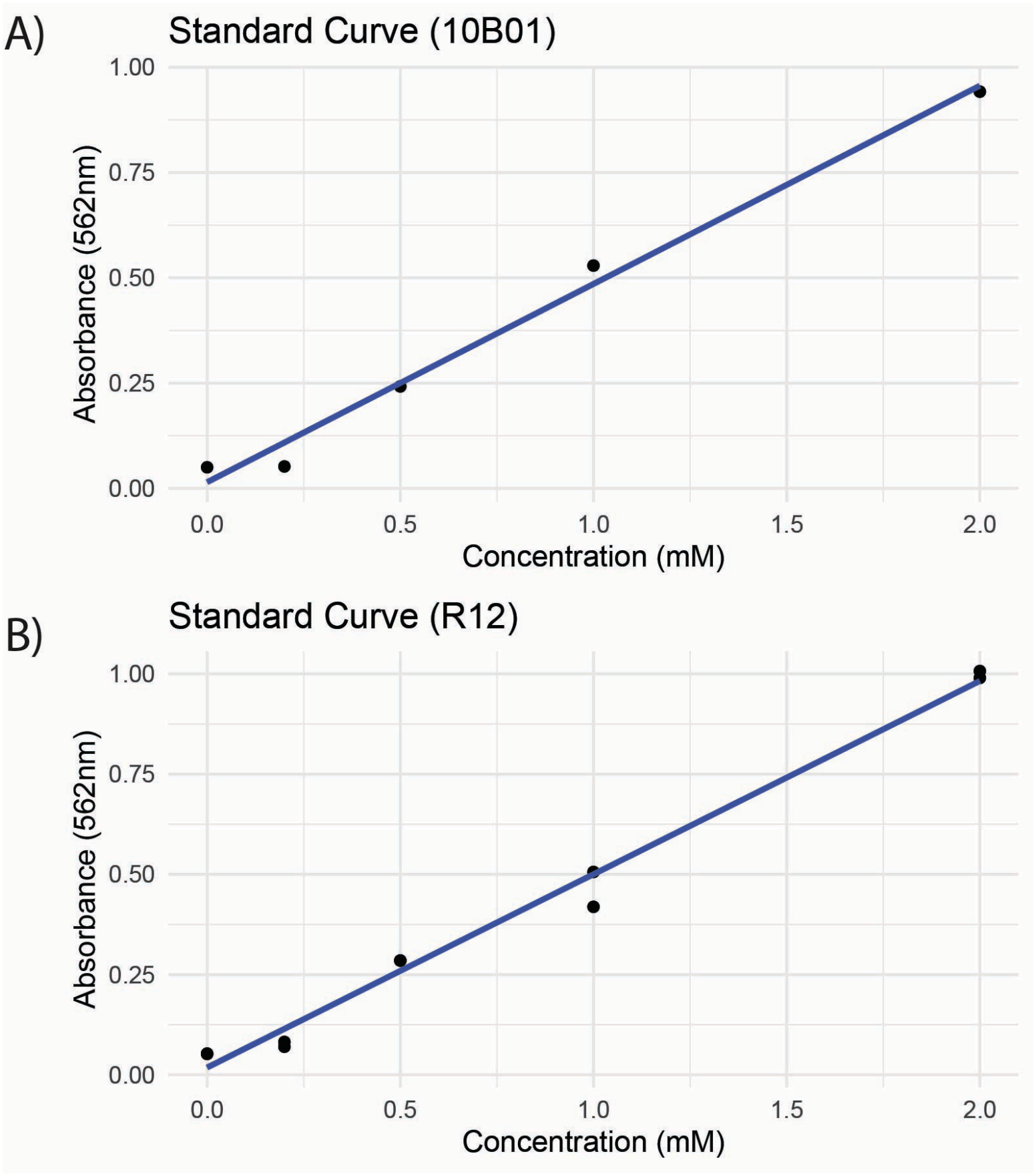
Representative standard curves used for quantifying iron reduction activity from the Ferrozine assay. Standard curves re-generated in duplicate every time the Ferrozine assay was performed. The standard curves used for the main experiments in figure 5C are shown here. Raw values are available in Table S6.

**Figure S3:**
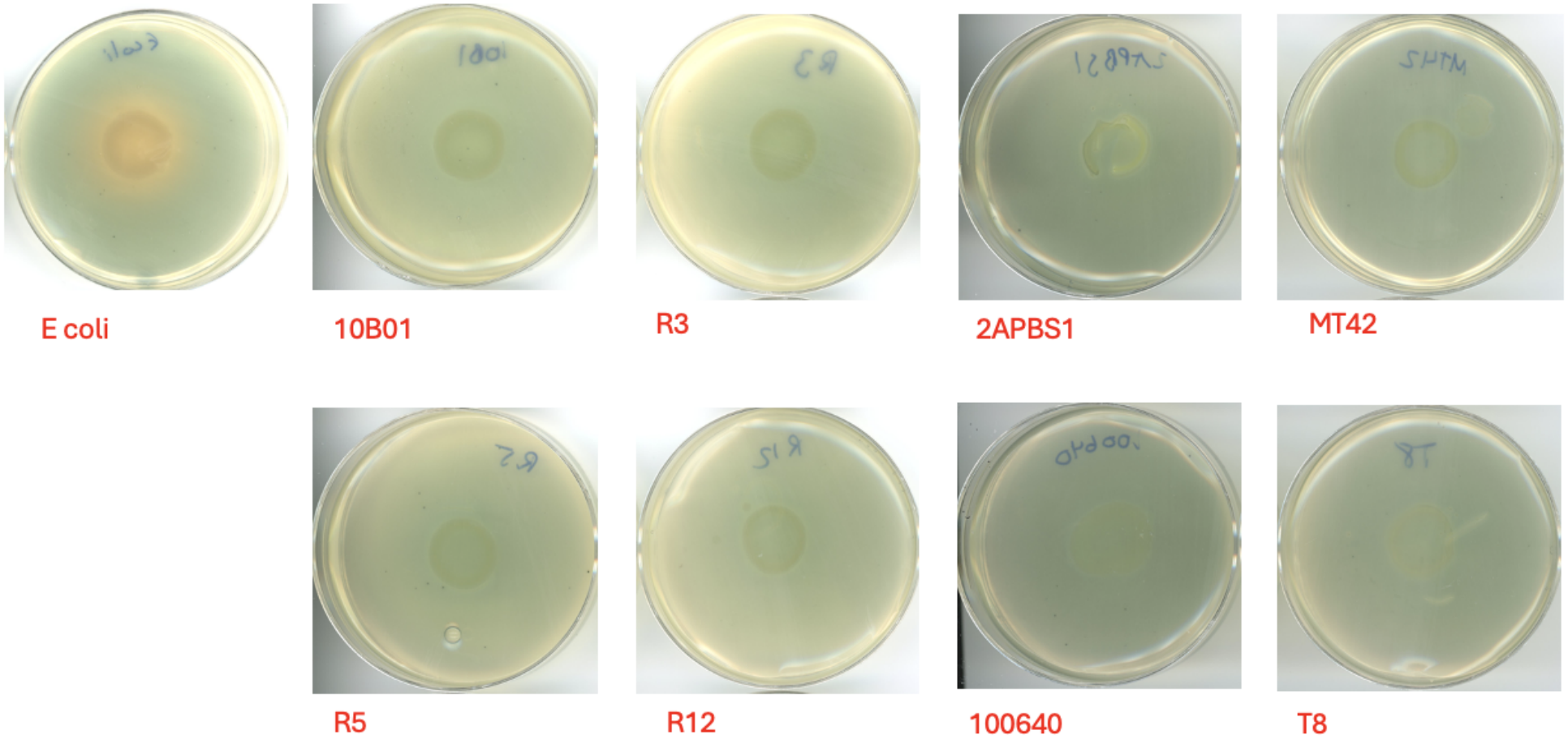
CAS assay did not reveal any siderophores produced by Rhodanobacter isolates. A CAS overlay assay was performed on eight ORR isolates to screen for siderophore production. E. coli strain EC100D was used as a positive control and exhibited the characteristic orange halo created from siderophore chelation activity.

**Figure S4:**
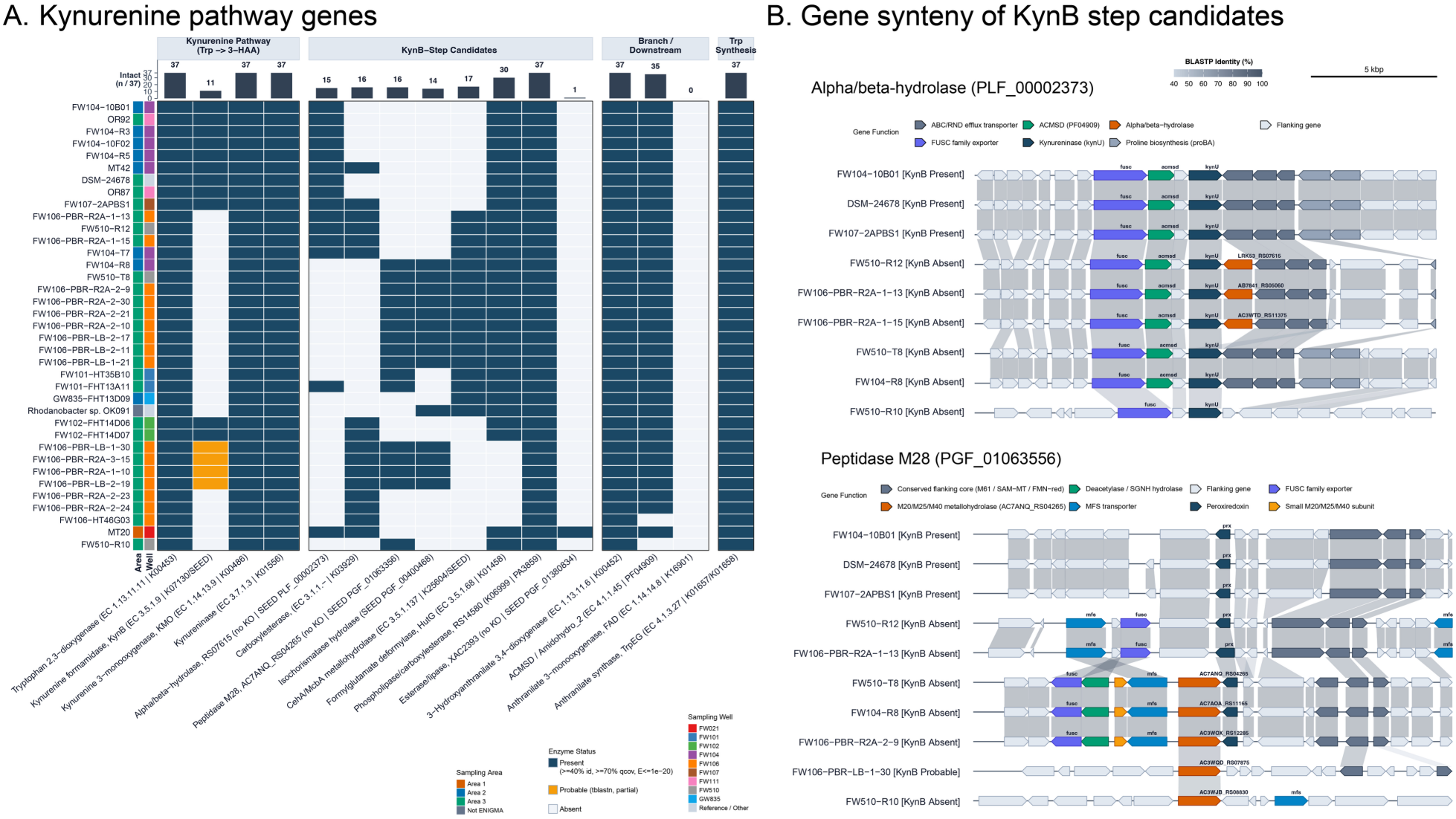
Kynurenine pathway genes in Rhodanobacter. **(A)** Presence/absence matrix of tryptophan degradation and 3-HAA biosynthesis genes across the 37 Rhodanobacter genomes. Eleven genomes contain KEGG annotations mapping to the full 3-HAA biosynthesis pathway. KynB (EC 3.5.1.9), an arylformamidase, was missing from the KEGG/SEED predictions for 26 genomes, but prior studies have demonstrated that related Xanthomonadales strains with experimentally active kynurenine pathways also lack this enzyme and suggest that alternative mechanisms, such as moonlighting or divergent enzymes, can accomplish this step. **(B)** Gene synteny of two KynB-step candidates. A divergent Alpha/beta hydrolase (PLF_00002373) was inserted immediately downstream of the KynU gene in 15 genomes and was absent in all kynB-encoding strains, while an M28-family peptidase (PGF_01063556) was enriched in an additional subset of kynB-deficient genomes.

